# Single-cell prime editing for high-resolution phenotyping of variant effects

**DOI:** 10.64898/2026.12.09.771837

**Authors:** Mélanie Gouley, Florian Hugi, Izaskun Mallona, Ab Meijs, Rick Farouni, Alessio Strano, Randall J. Platt

## Abstract

Methods such as Perturb-seq that couple functional genomics screens to single-cell RNA sequencing (scRNA-seq) generate rich descriptions of gene function across cellular contexts. However, they are mostly confined to perturbation types that do not reflect the diversity of the millions of known disease-associated genetic variants. Prime editing (PE) can introduce virtually any type of variant, but has not been exploited for scRNA-seq-coupled screens due to technical limitations, such as low editing efficiency. Here we develop single-cell PE Perturb-seq (scPE-seq), a method that overcomes low PE efficiency through cellular engineering and links individual genetic variants to their transcriptional consequences. We apply this to profile 86 variants in *SF3B1*, an essential spliceosomal gene recurrently mutated in multiple types of cancers and neurodevelopmental syndromes. Transcriptome-altering variants resolved into loss of function, change of function similar to the well-studied K700E mutation, and previously uncharacterized variants with distinct phenotypes. Variant scanning with scPE-seq thus captures effects missed by fitness screens, expanding the diversity of variant phenotypes open to systematic study and uncovering the multiple routes by which disease variants alter protein function and cell state.

## Introduction

The convergence of clustered regularly interspaced short palindromic repeats (CRISPR) perturbation technologies and single-cell RNA sequencing (scRNA-seq) into methods such as Perturb-seq and CROP-seq^1–3^ has enabled the comprehensive mapping of genetic perturbations to their transcriptomic phenotypes at scale. However, current Perturb-seq applications are largely restricted to perturbing by knockout or transcriptional modulation with CRISPR activation/inhibition (CRISPRa/i), whereas human diseases are frequently associated with uncharacterized single-nucleotide variants (SNVs) whose functional impact cannot be studied precisely with these perturbation modalities^4^.

To understand the functional effects of such disease-associated SNVs, high-dimensional readouts must therefore be coupled to more precise genome editing tools. While base editors have been coupled to transcriptomic readouts^5,6^ and can reach high editing efficiencies, they cannot introduce all possible substitutions and produce bystander edits^4^. Prime editing (PE) overcomes these limitations and has emerged as a powerful perturbation method to create the full range of SNVs^7–9^. However, PE suffers from low editing efficiencies and this presents a considerable challenge to the deployment of prime editors in high-throughput pooled screens^10^. For instance, an attempt to couple single-cell profiling (of a small panel of genes) with pooled PE variant screening was hindered by editing efficiencies below 3%^11^. As a result, the transcriptional effects of millions of uncharacterized disease-associated variants remain inaccessible to high-throughput single-cell phenotyping.

While PE efficiencies are generally low across many cell types, there are exceptions such as HAP1 cells, a near-haploid cell line derived from KBM7, that support PE with high efficiency^12,13^. HAP1 cells enabled a pooled PE screen for LOF variants^12^ but have not been leveraged to perform high-dimensional screens by coupling perturbations to scRNA-seq. We set out to create such a method focusing on variants in the Splicing Factor 3b Subunit 1 (*SF3B1*) gene for proof of principle.

*SF3B1* is the largest subunit of SF3B, a heptameric U2 small nuclear ribonucleoprotein (snRNP) that assembles with other four snRNPs step-wise to form the major spliceosome^14^. It consists of an N-terminal intrinsically disordered region (IDR) and a C-terminal solenoid formed by 20 repeats of the HEAT domain (HD)^14^. The HDs are crucial to create the scaffold that promotes the interaction between U2 snRNA and pre-mRNA for branch site recognition and stabilizes this interaction^14^. The importance of *SF3B1* is underscored by its essentiality across cellular contexts^15^. In addition, somatic missense mutations are associated with development of multiple cancer types, including myelodysplastic syndromes, chronic lymphocytic leukemia, uveal and skin melanomas, and breast and bladder carcinomas^16–22^. Many such variants occur within a ‘cancer hotspot’ region overlapping HEAT domains 4-7 (HD4-7) (**Fig. 1a**), but specific variants show stronger association with particular diseases for reasons that are not currently understood^21,23,24^. More recently, germline mutations resulting in neurodevelopmental disorders have also been described^25^. While the functional consequences of a few common mutations, such as K700E, have been extensively studied, the effects of hundreds of other known variants and the mechanisms by which they act remain uncharacterized.

**Figure 1.**
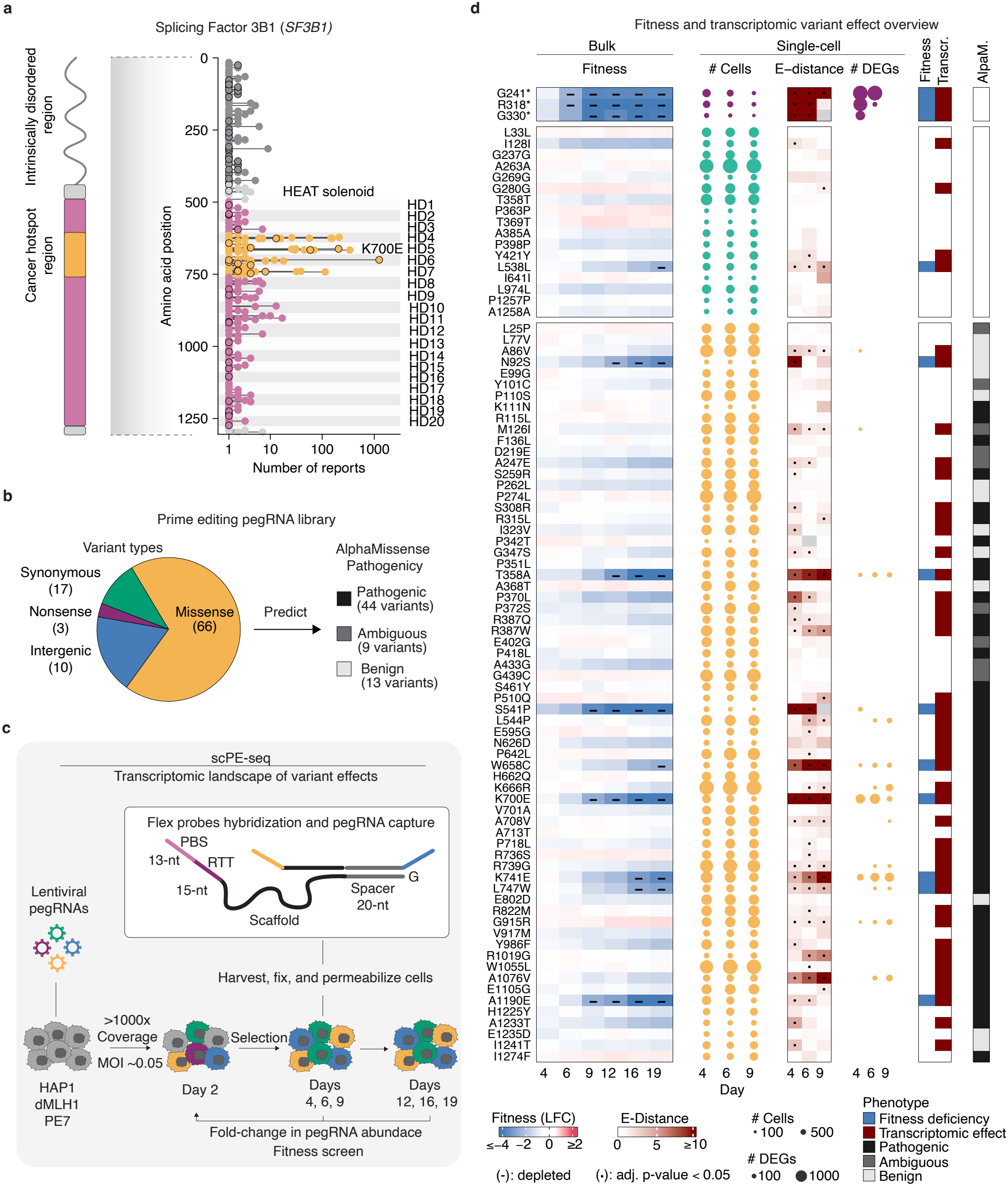
Pooled scPE-seq screen recapitulates bulk fitness effects and resolves transcriptome-perturbing variants in *SF3B1*. **a.** SF3B1 illustration with highlighted structural domains and corresponding literature reports for all COSMIC reported variants. Outlined variants are included in the prime editing guide RNA (pegRNA) library. **b.** Composition of the pegRNA library, consisting of 17 synonymous, 3 nonsense, 10 intergenic, and 66 missense variants. Among the missense variants, AlphaMissense pathogenicity score predicted 13 benign (0.06-0.33), 9 ambiguous (0.34-0.56), and 44 pathogenic (0.57-1.00) variants. **c.** Schematic overview of the pooled scPE-seq and fitness screening workflow. HAP1 dMLH1 PE7 cells were transduced with a lentiviral pegRNA library at MOI of ∼0.05 and >1000x coverage per pegRNA. After selection, cells were harvested at day 4, 6, and 9 for scPE-seq, which involves single-cell transcriptomic profiling with 10x Genomics Flex technology. Cellular transcripts and pegRNAs are captured simultaneously, with custom hybridization probes against the latter binding the spacer and scaffold sequences. In parallel, cells were collected at day 4, 6, 9, 12, 16, and 19 for fitness measurements based on pegRNA abundance relative to day 2. PBS: primer binding site; RTT: reverse transcription template. **d.** Overview of bulk fitness and scPE-seq screen results. For the bulk fitness screen, mean log2 fold change (LFC) values and statistically-significant depletions (-) are shown (LFC ≤ -2.2 & FDR < 0.05). For the scPE-seq screen, the subpanels show the number of cells captured with 10x Genomics GEM-X Flex v2, the transcriptomic shift measured by E-distance and its significance (.) (adj. p-value < 0.05), and the number of differentially expressed genes (DEGs, |LFC| ≥ 0.25 & FDR < 0.05) for variants with at least 10 DEGs. Annotations of each variant’s phenotype and AlphaMissense pathogenicity category are shown on the right side of the panel. Gray boxes in E-distance are n/a values (number of cells captured < 20); Transcr.: transcriptomic; AlphaM.: AlphaMissense pathogenicity type.

By developing a method integrating efficient PE with scRNA-seq in HAP1 cells, we functionally interrogated 86 *SF3B1* variants simultaneously. We successfully identified transcriptome- and fitness-altering variants with unique consequences, resolving into loss of function, K700E-like change of function, and previously uncharacterized variants with distinct phenotypes. In follow-up validation experiments, we profiled the splicing phenotypes arising from 16 variants and observed consistency with existing literature for previously described variants and variant positions, such as K700E, W658C, K666R, N626D, and K741E. We also revealed a broader diversity of splicing phenotypes for previously uncharacterized variants. These included a nonsense variant in the IDR (G241*) consistent with loss of function, two missense variants in HD7 (R739G and L747W) with splicing phenotypes broadly resembling K700E, an HD6 variant (A708V) with a weak splicing phenotype relative to the other K700E-like HD4-7 variants, a missense variant in the IDR (T358A) leading to high intronic retention, and four missense variants in other HDs (L544P, G915R, A1076V, A1190E) with unique profiles. The majority of transcriptome-altering variants, including half of those we characterized at the splicing level, were not identified based on fitness screening. Our results establish single-cell PE Perturb-seq (scPE-seq) as a method for high-resolution variant interrogation at scale, enabling the discovery of the diverse mechanisms through which SNVs alter protein function and cellular states.

## Results

### Pooled identification of fitness-affecting *SF3B1* variants in HAP1 cells

Screening *SF3B1* SNVs by PE requires a cellular model with editing efficiency high enough to yield sufficient cells per variant for robust transcriptome-level comparisons. We therefore set out to engineer a mismatch repair (MMR)-deficient HAP1 cell line harboring a genomically-integrated prime editor to enable efficient PE of the *SF3B1* locus. This model offers three advantages: (i) HAP1 cells can be engineered with multiple copies of a prime editor in their genome and are known to yield high PE efficiencies^13^; (ii) PE efficiency tends to be high in clonal lines with *MLH1* knockouts^8^; and (iii) the near-haploid genomic context enables the investigation of *SF3B1* variants in the absence of potential buffering from the wild-type allele, increasing our ability to detect variant effects on fitness and transcriptional profile. We therefore selected a highly efficient monoclonal PE7-expressing HAP1 dMLH1 line and confirmed that introduction of a nonsense variant or K700E, a well-characterized mutation that promotes alternative 3’ splice site use^16,24,26,27^, resulted in near-complete depletion of the transduced cell population within ∼6 days in a competitive proliferation assay (**Extended Data Fig. 1a**). Having established that PE recapitulates the essentiality of *SF3B1* in this haploid model, we next sought to determine whether this approach could resolve the fitness and transcriptomic consequences of clinically observed *SF3B1* SNVs.

Using PEGG^28^, we first designed pegRNAs against 546 of 556 *SF3B1* coding SNVs reported in ClinVar and/or COSMIC (April 2025), of which 433 could be targeted with high-quality pegRNAs (see Methods). From these we kept 86 pegRNAs with unique spacers (**Supplementary Table 1**), as the downstream 10x Genomics GEM-X Flex workflow requires spacer-specific probes separated by at least four nucleotides. The final variant-scanning library included 96 pegRNAs: 10 targeting intergenic locations as controls, 17 introducing synonymous mutations, 3 introducing nonsense mutations in the N-terminal intrinsically disordered region (IDR), and 66 introducing missense variants distributed across all *SF3B1* exons (**Fig. 1a**). One synonymous and 14 missense variants were located in the cancer hotspot region in HD4-7, whose mutation accounts for 84.6% of all *SF3B1* missense variants reported in COSMIC. The missense set covers all AlphaMissense prediction categories with 13 likely-benign, 9 ambiguous and 44 likely-pathogenic variants (**Fig. 1b**).

We first leveraged this pegRNA library to screen for variants that alter cellular fitness. Since *SF3B1* is an essential gene, variants altering its function are expected to be depleted in a bulk fitness screen. We therefore transduced the variant-scanning library in the HAP1 dMLH1 PE7 cell line at low multiplicity of infection (MOI < 0.05) while maintaining high library coverage (>1000x) through 19 days of screening, equivalent to ∼20-25 passages, and quantified pegRNA abundance by targeted amplicon sequencing 2, 4, 6, 9, 12, 16 and 19 days post-transduction (**Fig. 1c; Extended Data Fig. 1b-e**). By day 6 we observed a large negative log2 fold change (LFC) for the nonsense variants (G241*, R318*, G330*) and used this level of depletion, as well as statistical difference from intergenic controls, to establish a threshold for calling depleted variants (**Extended Data Fig. 1f**). Overall, we identified eight missense variants as depleted on any day (**Fig. 1d**, Fitness; **Extended Data Fig. 1g; Supplementary Table 2**), of which seven were predicted to be likely pathogenic by AlphaMissense and one (N92S) was predicted as likely benign. Among the missense variants, S541P, A1190E, and the cancer hotspot mutation K700E were called depleted already at day 9; T358A and N92S were first called depleted at day 12; K741E and L747W were first called depleted at day 16; and W658C was called depleted at day 19. This approach identified one synonymous variant (L538L) as depleted 19 days after transduction, suggesting that this codon change or PE of the *SF3B1* locus may contribute to fitness defects over time (**Fig. 1d**; **Extended Data Fig. 1f,g**). With only 1 of 17 synonymous variants exceeding our threshold, our approach appears to confidently distinguish SNV from unintended effects. These results demonstrate how efficient PE in HAP1 dMLH1 PE7 cells enables the high-throughput pooled identification of both established and previously uncharacterized *SF3B1* missense variants resulting in reduced cellular fitness.

### ScPE-seq screen resolves transcriptome-affecting *SF3B1* variants undetected by a fitness screen

Fitness screens directly quantify the effects of genetic variants on cellular proliferation but provide limited information about their underlying molecular mechanism. Additionally, variants that alter the transcriptome without affecting fitness remain undetected by such approaches. We therefore coupled pooled PE screening with scRNA-seq to create scPE-seq. Using 10x Genomics GEM-X Flex scRNA-seq technology with human whole-transcriptome amplification and custom pegRNA-targeted probes, we can capture pegRNAs alongside gene expression profiles from individual cells, enabling direct linkage of each genetic variant to its transcriptome.

HAP1 dMLH1 PE7 cells were transduced similarly to the bulk fitness screen with an average of 5,000 transduced cells per pegRNA, and cells were harvested on days 4, 6, and 9 (**Fig. 1c**). Multiple timepoints were chosen to capture the phenotypes of variants that may have effects on different time scales, as observed for fitness (**Fig. 1d**, Fitness; **Extended Data Fig. 1a**). Since HAP1 cells can diploidize over time and this can become a confounder, we confirmed with DNA staining that 100% of the cells at all timepoints remained near-haploid (**Extended Data Fig. 2a**). After quality control as well as filtering for detected genes, mitochondrial fraction, and counts per cell (**Extended Data Fig. 2b-e**), we recovered an average of ∼65,000 cells per timepoint. Of these, 46% had a single pegRNA assigned, resulting in a median of ∼260 single pegRNA-annotated cells per perturbation per timepoint (interquartile range 150-450; range 12-1,096; **Fig. 1d**, # Cells; **Extended Data Fig. 2f,g**).

We first asked whether changes in pegRNA abundance across the scPE-seq screen timecourse agreed with the variant fitness effects measured in bulk. We compared the LFC values across the two screens for day 9 against day 4 and observed a strong correlation (Pearson r 0.85) (**Extended Data Fig. 2h**), demonstrating that variants had a reproducible effect on fitness that could also be captured by scPE-seq. Next we investigated whether scPE-seq screening allows the identification of transcriptome-altering *SF3B1* variants.

To ask which variants result in transcriptomic shifts, we compared single cells from each variant to day-matched intergenic controls using the E-test^29^. The E-test is a variant-level test that asks whether the cells carrying a given pegRNA are distributed differently from control cells in expression space. After multiple testing correction, 31, 32 and 21 variants were significant at days 4, 6, and 9 respectively (45 unique variants), including all 12 fitness-affecting variants (Benjamini-Hochberg (BH) adjusted FDR < 0.05; **Fig. 1d**, E-distance; **Supplementary Table 2**). Out of all 51 variant-day combinations for synonymous variants, six showed a significant transcriptomic shift, three of which were timepoints for L538L which also dropped out in the bulk screen (**Fig. 1d**), indicating potential codon-level fitness effects or unintended effects of this pegRNA. Treating the remaining 16 synonymous variants without a fitness effect as negative controls implies that the E-test was well calibrated (3 hits out of 48, 6%) and we can confidently identify transcriptome-altering *SF3B1* variants.

Because even in HAP1 dMLH1 PE7 cells editing is expected to be incomplete, cells carrying each pegRNA comprise a mixture of edited and unedited cells, therefore we applied Mixscape^30^ to avoid signal dilution in downstream analyses^30^. Unlike the E-test, Mixscape is not a statistical test of whether a variant has an effect or not, but rather it separates, for each variant, the cells whose transcriptome is shifted away from that of control cells (‘perturbed’) from those that are indistinguishable from controls. Mixscape identified perturbed populations for 22 variants, 21 of which were E-test significant, and all of which had differentially expressed genes between Mixscape perturbed and control cells (Wilcoxon rank-sum test, |LFC| ≥ 0.25, FDR < 0.05; **Fig. 1d**, # DEGs; **Supplementary Table 2**). Variants that were significant in the E-test but for which Mixscape failed to identify perturbed cells are those that shift the transcriptome detectably at the population level, but too subtly to identify individual edited cells. We decided to focus only on the Mixscape perturbed cells for further characterization. Comparing both screen readouts across timepoints, 12 variants affected fitness and transcriptome, 34 changed the transcriptome without a fitness defect, and 40 showed no detectable effect. Overall, these results establish scPE-seq screening and show that it provides insights into fitness effects comparable to a bulk screen while additionally detecting non-fitness-affecting variants inducing transcriptomic shifts.

### Time-resolved single-cell profiling reveals effects of *SF3B1* variants on transcriptional programs

The detection of transcriptome-altering variants that do not affect fitness demonstrates the need for scPE-seq screens to provide a more complete picture of variant function and raises the question of whether the detected transcriptomic shifts are variant-specific. Projecting Mixscape perturbed cells and intergenic controls across timepoints into a supervised linear-discriminant space^30^ suggests that variants do not affect cells along one common axis, as cells of different variants extend in different directions from the control cells (**Fig. 2a**). To characterize these effects, we identified recurrent patterns of coordinated gene expression de novo from the data using consensus non-negative matrix factorization (cNMF, Methods)^31^. cNMF describes each cell as an additive mixture of gene expression programs which can reflect cell identity and/or cellular activities, such as cell cycle progression or stress responses^31^. These programs are learned from expression data alone, relying neither on timepoint or variant labels, nor on prior knowledge, such as known pathways, gene sets, or regulons. Compared with differential gene expression, this increases sensitivity to coordinated shifts in co-regulated genes and splits simultaneous changes into separate programs that can each be tested on their own^32^ so that weaker effects are not hidden by the strongest one^31,33^. The gene expression of all single-pegRNA cells from days 4, 6 and 9 was factorized into a matrix W describing the contribution of each gene to 15 distinct gene expression programs and a matrix H describing the usage of each program across cells (**Fig. 2b,c; Extended Data Fig. 3a-c; Supplementary Table 3**). The number of programs was chosen at a local maximum of solution stability. We annotated each of the 15 programs (p1–p15) by gene set enrichment analysis (GSEA)^34^ of all genes ranked by their association with the programs (Methods; **Fig. 2c; Extended Data Fig. 3d**; **Supplementary Tables 3,4**). Most of the programs could be confidently interpreted based on coherently related enriched biological processes, while others had fewer or more mixed annotations (**Supplementary Table 4**). The programs spanned cell cycle regulation (e.g., p4, p6, p7), metabolic states (e.g., p3, p5), stress responses (e.g., p8, p15), as well as lineage gene derepression and matrisome (e.g., p10, p12, p13).

**Figure 2.**
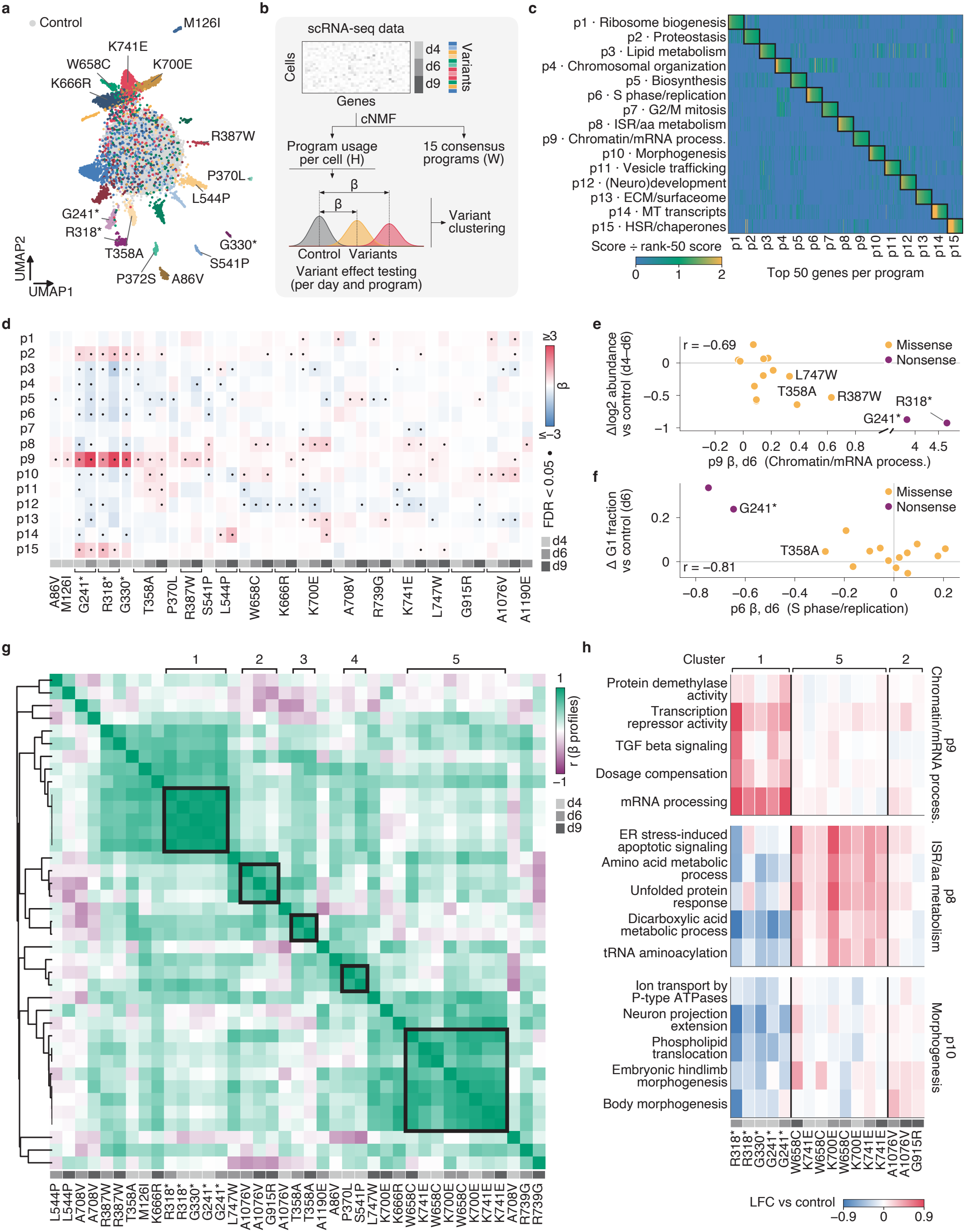
Consensus gene programs resolve the transcriptional effects of *SF3B1* variants. **a.** Uniform manifold approximation and projection (UMAP) of Mixscape linear discriminant analysis of Mixscape perturbed and control cells pooled across day 4, day 6 and day 9. Coloring by variant. **b.** Analysis overview. Variant and control cell transcriptomes from day 4-9 were factorized by consensus non-negative matrix factorization (cNMF) into 15 gene expression programs (W) and their usage in each cell (H). For each variant, day, and program, the program usage of the variant’s Mixscape perturbed cells was tested against control cells using ordinary least squares regression. Variants were then clustered by their β profiles, the vectors (β_1_, …, β_15_) of their effects on the 15 programs. **c.** Top 50 genes (columns) of each program (rows) ordered by the coefficient from regressing a gene’s z-scored expression on program usage (cNMF gene spectra score). The color denotes each gene’s score divided by the corresponding program’s 50th-ranked score, capped at 2. Program labels summarize pre-ranked GSEA of the gene-spectra scores against Gene Ontology (GO), Hallmark and Reactome gene sets (see Methods). **d.** Effects of variants on program usage. The color denotes the difference in usage between a variant’s Mixscape perturbed cells and control cells of the same day in units of standard deviations of program usage across all cells (β). The scale is capped at ±3. Variant-day combinations with at least one program at FDR < 0.05 are shown. Black dots indicate significant effects (FDR < 0.05). **e.** Change in program usage (β) of p9 (chromatin/mRNA processing) at day 6 against the change in abundance of cells carrying the variant pegRNA from day 4 to day 6 relative to control cells for the 15 variants tested at day 6. Abundance change is the log2 of the variant/control cell-count ratio at day 6 divided by that ratio at day 4. r denotes Pearson correlation. **f.** β of p6 (S phase/replication) at day 6 against the change in the G1 fraction of Mixscape perturbed cells relative to control cells at day 6, for the 15 variants tested at day 6. Cell cycle phases were assigned from S phase and G2/M marker scores. r denotes Pearson correlation. **g.** Similarity of variant effects. The color shows the Pearson correlation between the β profiles (β_1_, …, β_15_) of the variant-day combinations. Variant-day combinations that significantly affected at least one program are shown. The dendrogram shows consensus clustering over 1,000 repeats of the analysis on random subsets of 70% of the cells per variant and control condition. Outlined and numbered: clusters in which every pair of members was clustered together in ≥ 90% of the repeats. **h.** Expression of gene sets enriched in the programs that define clusters 1,5 and 2 in the variant-day profiles of these clusters. The five most significant positively enriched gene sets of each program are shown, ranked by FDR, then normalized enrichment score (NES). The color denotes the median LFC between Mixscape perturbed cells and same-day control cells of the ten highest-ranked genes of each set by gene-spectra score.

We then quantified the effect of each variant on these gene expression programs by regressing per-cell program usage on variant labels, using same-day intergenic control cells as the reference. The resulting effect β is the difference in program usage between variant and control cells on each day (**Supplementary Table 5**), with the effect of each variant on all 15 programs on one day, the vector (β_1_, …, β_15_), forming its β profile. To avoid confounding variant effect with pegRNA editing efficiency, we pre-filtered variant populations to perturbed cells identified by Mixscape. Of the 21 variants tested, 20 significantly changed the usage of at least one program on at least one day (FDR < 0.05; 39 of 42 variant–day profiles; **Fig. 2d**; per-cell usage in **Extended Data Fig. 3e**). We tested whether the identified variant effects tracked specific cellular phenotypes by comparing them with two population-level readouts: the change in cell abundance over time and cell-cycle phase ratios (**Extended Data Fig. 3f**). Changes in single-cell abundance from day 4 to day 6 were inversely correlated with increased p9 β (r = −0.69; **Fig. 2e**). While the annotation of this program included a mix of terms related to gene expression regulation, such as transcription repressor/activator activity, (de)methylation of DNA and histones, and mRNA processing (**Supplementary Table 4**), its association with reduced abundance enabled us to interpret it as correlated to impaired fitness. Lower cellular abundance was also accompanied by decreased usage of anabolic and proliferative programs, most strongly p5 (biosynthesis, r = 0.75) and p4 (chromosomal organization, r = 0.67). In addition, we determined that accumulation of cells in the G1 phase relative to control was correlated with decreased p6 usage (r = −0.81; **Fig. 2f; Extended Data Fig. 3f**), supporting the annotation of this program consisting largely of S-phase and DNA replication genes. Offering further support for the relevance of the identified programs, in a held-out biological replicate of the scPE-seq screen harvested at day 9 and not part of the factorization we observed high reproducibility of both the identified variant effects (r = 0.75 across the 41 day-9 hits; **Extended Data Fig. 4a**) and the program-level patterns of variant effects (**Extended Data Fig. 4b**). This indicates that the identified programs generalize to unseen cells and that the described variant effects reflect underlying biology.

Each of the 15 programs was significantly altered by at least one variant on at least one day. To assess whether the variants were leading to shared or distinct effects, we clustered them based on their effect across the 15 programs (β profiles). To avoid sampling noise, we did this on 1,000 repeatedly sampled random subsets of 70% of cells and retained consensus clusters^35^ in which each variant pair co-clustered in at least 90% of the repeats. This procedure yielded five clusters containing 20 of the 39 variant-day profiles with at least one significant program effect (mean silhouette width 0.64, versus −0.19 for random groups of equal size, p < 0.0001; **Fig. 2g; Extended Data Fig. 4c,d**). Additional variants share these patterns but were not assigned at the same co-clustering cut-off. The similarity of the variants β profiles was reproduced in the held-out day 9 replicate (Mantel r = 0.58, p < 0.001; **Extended Data Fig. 4e**)^36^. The two largest clusters together held 13 of the 20 clustered variant-day profiles. Cluster 1 contained the three nonsense variants (G241*, R318*, and G330*) and was mainly defined by strong usage of p9 (chromatin/mRNA processing), the program most associated with reduced fitness. It also showed an increase in p15 (HSR/chaperones) and p2 (proteostasis), and reduction in p3 (lipid metabolism), p5 (biosynthesis), and in proliferative programs p4 (chromosomal organization) and p6 (S phase/replication) (**Fig. 2d**). The second major cluster (cluster 5) was defined mainly by strong usage of p8 (ISR/aa metabolism) and reduced p12 ((neuro)development) usage. Cluster 5 contained the well-characterized K700E variant together with W658C and K741E, each across several days. The variants in both cluster 1 and 5 reduced fitness in our bulk fitness screen, with the nonsense variants showing more rapid depletion (**Fig. 1d**), indicating that fitness defects can arise from different underlying transcriptional phenotypes.

The three remaining clusters (**Fig. 2g**, clusters 2, 3, 4) were smaller. Cluster 2 contained A1076V (days 6 and 9) and G915R (day 9), two variants lying outside the *SF3B1* cancer hotspot region which did not affect cellular fitness, and displayed reduced p13 (ECM/surfaceome) and increased p10 (morphogenesis) (**Fig. 2d**). Cluster 3 (T358A at days 6 and 9) was similar to the nonsense variants of cluster 1, showing an increase in p9 (chromatin/mRNA processing) and reduction in p5 (biosynthesis). Unlike the nonsense variants of cluster 1, cluster 3 additionally exhibited an increase in p10 (morphogenesis) and p11 (vesicle trafficking). Cluster 4 (P370L and S541P at day 4) showed modest increases in p8 (ISR/aa metabolism) and p9 (chromatin/mRNA processing).

The program shifts that defined clusters 1, 5 and 2 were also visible at the gene and single-cell level. They were reflected in the direction of expression change of the leading-edge genes of each program’s most enriched gene sets (**Fig. 2h**), differential expression of the top-ranked genes for these programs (**Extended Data Fig. 4f**), and per-cell differences in program usage (**Extended Data Fig. 4g**). Taken together, scPE-seq revealed clear nonsense and K700E-like transcriptional signatures, as well as multiple and often variant-specific ways in which *SF3B1* variants alter gene expression.

### Differential splicing analysis highlights shared and diverging splicing phenotypes

To validate the transcriptional phenotypes measured in the scPE-seq screen and to characterize how different variants alter *SF3B1* function in splicing regulation, we transduced HAP1 dMLH1 PE7 cells in an arrayed format with pegRNAs introducing a subset of screened variants and performed total RNA-seq six days post transduction (**Extended Data Fig. 5a**). In particular, we selected one nonsense variant with surviving cells at day 6 (G241*), 13 missense variants with different transcriptional phenotypes, and two synonymous and two intergenic controls. Because bulk readouts are susceptible to being confounded by differences in editing efficiency among pegRNAs, we also collected genomic DNA and quantified editing outcomes using CRISPResso2^37^. PE efficiency ranged between 11.1% (N626D) and 59.5% (G915R) with a mean of 34.7%. Unintended indels were created at much lower rates, ranging between 0.2% and 9.6%, with a mean of 3.6% (**Extended Data Fig. 5b**). In addition to this independent DNA-level measurement, we calculated the extent of editing in the expressed *SF3B1* transcripts by counting the edited and reference alleles for each editing target site in the RNA-seq reads covering *SF3B1.* This highlighted that each RNA sample exclusively carried the edit corresponding to its transduced pegRNA (**Extended Data Fig. 5c**) and that the DNA- and RNA-level editing readouts were highly correlated (**Fig. 3a**). The main exception to this high correlation was the nonsense variant, where the percentage of edited transcripts was lower than that of the edited genomes, pointing to likely downregulation of the edited transcript via nonsense-mediated decay. Indeed, G241* was the only variant that resulted in a significant decrease in *SF3B1* expression compared to intergenic control (**Fig. 3b**).

**Figure 3.**
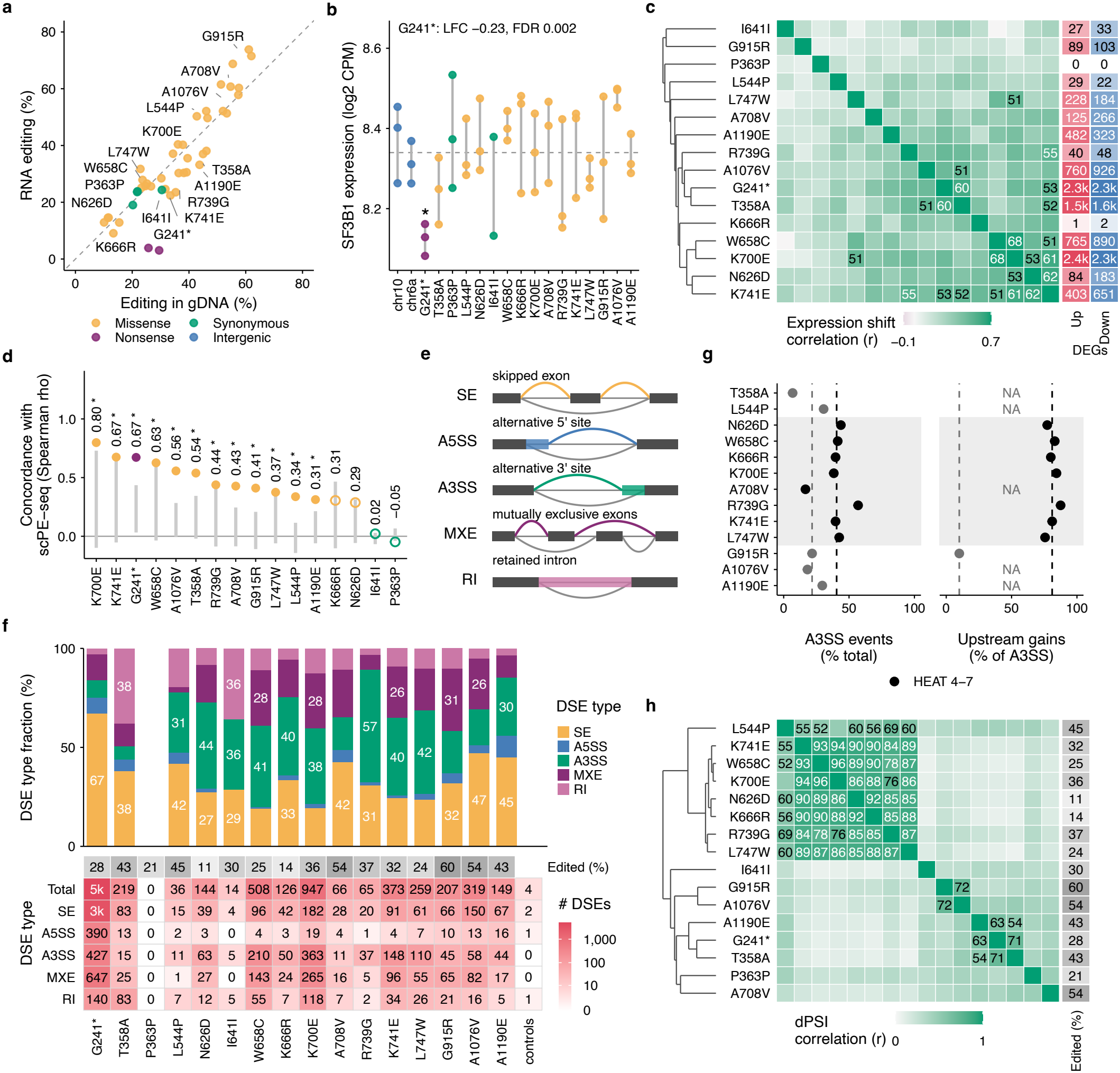
Arrayed *SF3B1* edits reproduce screen expression changes and result in distinct splicing signatures. **a.** Editing efficiency measured in RNA vs genomic DNA (gDNA) six days after arrayed pegRNA transduction of HAP1 dMLH1 PE7 cells. Dots represent transduction replicates (three per variant, two for I641I) colored by variant type, and the dashed line represents identity. **b.** *SF3B1* expression (log2 counts per million (CPM)) across variants and intergenic controls. Dots represent pegRNA transduction replicates colored by variant type, the dashed line represents median expression across variants, the asterisk indicates differential expressed genes (DEGs) with FDR < 0.05 (edgeR). **c.** Pairwise correlation of *SF3B1* edits on expression changes (Pearson r on 4,676 genes differentially expressed in at least two variants), hierarchically clustered. Right: number of DEGs up- (red) and down- (blue) regulated for each variant against the intergenic controls (edgeR). Numbers in cells show Pearson r × 100 for r ≥ 0.5. **d.** Concordance of expression changes between total RNA-seq and the scPE-seq (Spearman rho, 796 genes differentially expressed for at least one variant in both methods). The correlation of each variant across both platforms (dots, colored by variant type) is compared to the range of cross-variant correlations (gray bars); filled dots and asterisks indicate that the same-variant correlation ranks first. **e.** Differential splicing event types from rMATS. **f.** Overview of differential splicing events (DSEs) per variant. Top: relative abundance of splicing event types per variant; bottom: number of DSEs per variant, total and by event type. DSEs are called for each variant against the intergenic controls (rMATS-turbo; FDR < 0.05, |dPSI| ≥ 0.1, at least 20 reads per replicate). The gray row indicates editing efficiency measured on genomic DNA. The ‘controls’ condition reports events detected comparing one intergenic control against the other. **g.** A3SS events among DSEs (left) and upstream acceptor gains among A3SS ranging 10-30 nt (right). The range of HEAT domains 4-7 is shaded; dashed lines represent group medians (Wilcoxon rank-sum). NA: less than five events in 10-30 nt window. **h.** Pairwise correlation of splicing changes (dPSI, Pearson r on 751 events differentially spliced in at least two variants), hierarchically clustered. Right, percent edited alleles in the genomic DNA. Numbers in cells show Pearson r × 100 for r ≥ 0.5.

Beyond any effect on *SF3B1* itself, variants exhibited distinct transcriptional phenotypes, with the number of differentially expressed genes (DEGs) per variant ranging from 0 for P363P to 4,634 for K700E (**Fig. 3c**). The top five missense variants by number of DEGs were K700E, T358A, A1076V, W658C, and K741E. While low editing efficiencies may preclude DEG identification in bulk samples, the magnitude of the transcriptomic signature was generally not accounted for by differences in editing efficiency (**Extended Data Fig. 5d**), indicating that the number of identified DEGs reflects the severity of phenotype arising from introducing each variant.

To check the concordance of transcriptional phenotypes captured in the scPE-seq screen versus this arrayed bulk RNA-seq validation, we first compared the DEGs for the same variant called in both approaches and found that more than 95% moved in the same direction (**Extended Data Fig. 5e**). We then defined a common set of 796 genes, measured in both experiments and differentially expressed for at least one *SF3B1* variant. Over this set, the scPE-seq-derived LFCs of each variant correlated more strongly with the bulk RNA-seq LFCs of the same variant than with those of any other variant (**Fig. 3d**), indicating that the transcriptional signatures are variant-specific and consistent across assays. The only exceptions were the two synonymous variants and the two missense variants with lowest editing efficiency (K666R, N626D).

Given the function of *SF3B1* as an essential splicing factor, we next used the bulk RNA-seq data to identify the splicing events associated with each variant and to ask how they relate to changes in gene expression. We used rMATS-turbo^38^ to quantify changes in five splicing event types, namely skipped exons (SE), use of alternative 5’ or 3’ splice sites (A5SS, A3SS), mutually exclusive exons (MXE), and retained introns (RI) (**Fig. 3e**). Criteria to include splicing events and call differential splicing events (DSEs) were calibrated so that a comparison between two intergenic control populations called almost no DSEs (**Extended Data Fig. 5f**). With these criteria, the synonymous variants also showed few or no DSEs (P363P 0, I641I 14). Total DSEs for missense variants ranged from 36 for L544P to 947 for K700E, while the nonsense variant resulted in 4,860 DSEs (**Fig. 3f**). As for DEGs, the number of DSEs per variant was not simply a reflection of editing efficiency but rather of severity of phenotype (**Extended Data Fig. 5g**).

DSEs associated with G241* were predominantly SEs, with this event type constituting 67% of all detected DSEs (**Fig. 3f**). This is consistent with previous reports of DSE distribution upon *SF3B1* knockdown^39,40^, indicating that the splicing profile of this nonsense variant aligns with that expected from loss of function. Among missense variants, SEs were also common (range 19-47%) but for 7 of 13 the predominant DSE type was A3SS (**Fig. 3f**). Predominance of A3SS has been extensively reported for K700E and other variants in the cancer hotspot of HD4-7^16,24,26,27^. Consistent with this, an increase in A3SS events was associated with position within the protein, with variants in HD4-7 displaying a higher percentage of A3SS events out of all DSEs (median 40.5%, n=8) compared to variants outside this region (median 21.7%, n=5, Wilcoxon rank-sum p-value = 0.019) (**Fig. 3g**). Some poorly-characterized variants (R739G and L747W) shared a similar splicing pattern as previously-characterized variants (K700E, W658C, N626D, K666R, and K741E), suggesting that they act similarly to K700E and disrupt branchpoint selection (median dPSI correlation r = 0.85, range 0.76-0.89) (**Fig. 3f-h**). We thus refer to these novel variants as K700E-like. A708V was the only exception among HD4-7 variants, with 17% A3SS (though out of a relatively small number of DSEs) and a splicing profile less well correlated with the K700E-like variants (**Fig. 3f-h**), highlighting that specific variants may result in distinct phenotypes even when located within the cancer hotspot region.

To further characterize the A3SS events, we quantified the direction of the gained acceptor shift - that is, the position of the alternative 3’ splice site whose use increases when the variant is introduced compared to the 3’ splice site used in the controls. Specifically, we focussed on annotated or novel acceptors 10 to 30 nt from the competing site, since gained acceptors for a few HD4-7 cancer hotspot variants have been shown to be preferentially located in this distance window upstream of the canonical acceptor^16,24,41^. To ensure reliable quantification, we focused on variants with at least five such events, leaving seven K700E-like HD4-7 variants and one variant outside of this region (G915R). All K700E-like variants showed a preferential (76-88%) upstream shift of the gained acceptor (**Fig. 3g**). In contrast, the HD11-localized G915R variant showed a 90% downstream shift of the gained acceptor (**Fig. 3g**, **Extended Data Fig. 5h**). These data are consistent with a previous report^21^ of a different HD11 variant (E902K), supporting the view that even within the same type of splicing event (A3SS), variants in different *SF3B1* domains result in distinct splicing phenotypes.

The splicing phenotypes of non-HD4-7 variants were generally dissimilar from the K700E-like variants, with L544P showing some limited similarity (**Fig. 3h**). T358A and A1190E were partially correlated with G241* (dPSI correlation 0.71 and 0.63 respectively), suggesting a loss-of-function component to their signature, though T358A was notably distinct in being the only variant with a high percentage of RI (38%) (**Fig. 3f**). G915R and A1076V also showed some similarity (dPSI correlation 0.72), as they did in the scPE-seq screen where they made up cluster 2 (**Fig. 2g**), without much similarity to either G241* or K700E-like variants. These results highlight that many variants in *SF3B1* affect splicing in unique ways that are unlike classic loss of function or K700E-like effects, illustrating the ability of scPE-seq to uncover variants with distinct mechanisms.

### Variants identified by scPE-seq screening expand our knowledge of the *SF3B1* phenotypic landscape

Having characterized the type of DSEs associated with each variant, we next asked whether modelling the variants in HAP1 cells resulted in DSEs similar to those previously reported in somatic mutations carriers in cancer cohorts. In particular, we analyzed published cohorts of breast carcinoma (BRCA) carrying K700E mutations, uveal melanoma (UVM) carrying K666 or R625 mutations, skin cutaneous melanoma (SKCM) carrying R625H mutations, and bladder carcinoma (BLCA) carrying E902K mutations^16,21^. Cohort splicing was quantified with SplAdder^42^ via OncoSplicing^43^ for TCGA data and from the published junction counts for UVMs from Alsafadi *et al*. For each cohort we then quantified the percentage of DSEs of each type shared with each of our validated variants in HAP1 cells (**Fig. 4a**). This revealed many significant overlaps, the highest being between our K700E HAP1 cells and the K700E BRCA cohort where shared events constituted 71% of HAP1 DSEs and 27% of the cohort DSEs (57-fold enrichment over chance, hypergeometric test p-value < 0.001). The largest sharing of A3SS events was between cancer cohorts with mutations in HD4-7 and our K700E-like variants (all missense variants in this region except A708V). Variants outside HD4-7 had limited or no overlap with A3SS events across cohorts. This is consistent with all but one of the cohorts having *SF3B1* mutations in HD4-7. For the one cohort with a mutation outside of HD4-7 (E902K BLCA), we observed little to no overlap with any of our variants. RI events had a comparable pattern of similarity for K700E-like variants, though less pronounced. In contrast, the events shared between cohorts and variants outside HD4-7, including G241*, T358A, G915R, A1076V, and A1190E, were mostly SE (**Fig. 4a**). Taken together, these data show that HAP1 cells can model the splicing events being observed in cancer cohorts harboring *SF3B1* mutations in the same residues, that K700E-like variants have consistent molecular phenotypes across cohorts and cell types, and that non-cancer-hotspot mutations have distinct and diverse molecular phenotypes.

**Figure 4.**
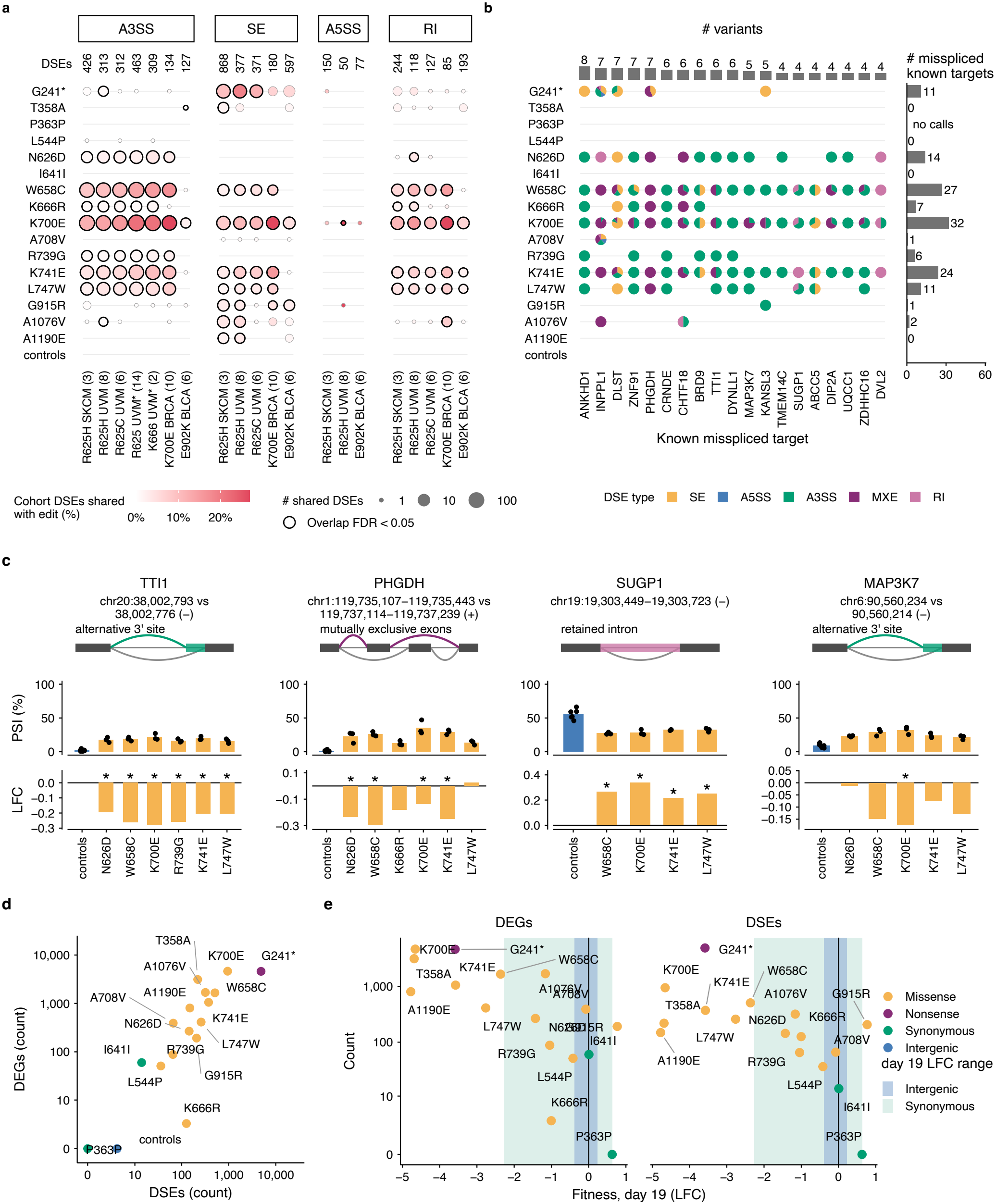
Prime edited *SF3B1* variants recapitulate missplicing of known targets in human cancers in a variant-dependent manner. **a.** Overlap of *SF3B1* variant DSEs with *SF3B1*-mutant patient cohorts per splicing event type. Dot color represents the percentage of tumor DSEs also called in the variant, dot size the number of shared DSEs; overlaps with FDR < 0.05 (hypergeometric test) have black outlines. The numbers of mutation carriers and DSEs in each cohort are reported at the bottom (in brackets) and at the top, respectively. All cohorts are from the cancer genome atlas (TCGA), except those marked with asterisk which are from Alsafadi *et al*, 2016. **b.** DSEs in a curated list of *SF3B1* misspliced targets. Pies show the distribution of splicing event types per target and variant. The numbers of variants with a DSE in the target and misspliced known targets per variant are reported at the top and to the right, respectively. **c.** Splicing and expression changes of known *SF3B1* targets. Top: illustration of splicing event type; middle: PSI per variant for particular DSE; bottom: changes in expression of corresponding gene. Bars represent mean for missense variants (yellow) or intergenic control (blue), asterisks indicate FDR < 0.05 (edgeR). Also see **Extended Data Fig. 6** for a further five examples. Genomic coordinates (GRCh38) indicate location of alternative sites (A3SS) or segments (MXE, RI). **d.** Correlation between number of DEGs and DSEs per variant. Each point represents a variant, colored by variant type. **e.** Number of DEGs (left) and DSEs (right) versus day 19 fitness effect (LFC against day 2) in the bulk fitness screen (Fig. 1). Bands represent the LFC range for intergenic controls (blue) and synonymous variants (green).

A similar picture emerged when we considered misspliced genes rather than specific splicing events, as many known *SF3B1* missplicing targets carried a DSE for at least one variant (**Fig. 4b; Supplementary Table 6**). These included *MAP3K7*, shown to underlie development of anemia in myelodysplastic syndromes^44^, and *BRD9*, a tumor suppressor whose reduced expression drives cancer growth in UVM^45^. For several known target genes and *SF3B1* variants, the DSEs were accompanied by differential expression of the gene, including for *TTI1*, *PHGDH*, *SUGP1*, *MAP3K7*, *DLST*, *TMEM14C*, *BRD9*, *SEPTIN6*, and *SEPTIN2* (**Fig. 4c**; **Extended Data Fig. 6a**). For some of the target genes, we identified multiple types of DSEs across variants (**Fig. 4b**). Consistently with the literature mostly focusing on K700E and a few other HD4-7 variants, more known missplicing target genes were identified for variants in this region, in particular N626D, W658C, K700E, and K741E. Overall, these analyses show that modelling of *SF3B1* variants in HAP1 cells recapitulates many splicing phenotypes observed in cancer cohorts, particularly for K700E-like HD4-7 variants, while also uncovering non-canonical phenotypes observed for variants outside this region.

We then turned to investigating the relationship between splicing and transcriptional phenotypes among validated variants. The total number of DSEs and total number of DEGs were well correlated (Spearman 0.89), also after accounting for fitness effects (partial correlation 0.78) (**Fig. 4d**). Genes with DSEs were significantly enriched among DEGs, consistent with alterations in splicing commonly resulting in differential expression of the affected genes (**Extended Data Fig. 6b**). Among the DEGs with DSE events, the direction of the expression change was not consistent across variants or genes (**Extended Data Fig. 6c)**, implying that different types of differential splicing events may have different effects on gene expression.

Finally, we evaluated the relationship between transcriptional, splicing, and fitness phenotypes. We did not observe a correlation between decreased fitness and the relative frequency of particular types of splicing events (**Extended Data Fig. 6d**), but rather decreased fitness was correlated with total number of DSEs and total number of DEGs (**Fig. 4e**). This comparison highlighted multiple classes of variants with small or no impact on fitness, including K700E-like variants with low editing efficiency or smaller effect size (N626D, K666R, R739G) and variants with distinct splicing and transcriptional profiles residing either within (A708V) or outside (G915R, A1076V) HD4-7 (**Extended Data Fig. 6e**). Overall, our results show that variant-scanning with scPE-seq captures variant effects that fitness screens do not capture, thereby expanding our knowledge of the *SF3B1* variant phenotype landscape and enabling a more comprehensive understanding of the multiple ways in which disease variants can affect protein function.

## Discussion

Understanding the functional effects of disease-associated SNVs through variant-scanning screens requires technologies able to introduce such variants efficiently and high-dimensional readouts that allow characterization beyond effects on fitness or on specific markers. In this study we developed scPE-seq to enable efficient PE screening coupled with scRNA-seq readouts. We demonstrated the utility of scPE-seq by screening 86 SNVs in the essential splicing factor *SF3B1*, identifying transcriptome-altering variants, and characterizing the splicing phenotypes of a subset of the identified variants to reveal a broad diversity of molecular phenotypes.

Nonsense variants in the N-terminal IDR region (G241*, R318*, and G330*) resulted in strong transcriptional phenotypes and rapid cell death, and for G241* we showed decreased *SF3B1* expression and altered splicing with a predominance of exon skipping. These results are consistent with a loss of function phenotype, similar to what has been previously reported upon *SF3B1* knockdown^39,40^. Interestingly, skipped exons have been reported to be the most common alternatively spliced event also upon downregulation of many other splicing and RNA-binding factors^46^.

Given the prevalence of mutations in the cancer hotspot in HD4-7, in particular K700E, much previous work has focused on the effects of variants in this region, which characteristically result in upstream-shifted alternative (cryptic) 3’ splice sites^24^. We demonstrate similar splicing phenotypes (event types and alternatively spliced genes) in HAP1 cells for previously studied variants or residue positions (K700E, W658C, N626D, K666R, K741E), as well as for two newly-characterized K700E-like variants in this region (R739G and L747W). Since previous work has highlighted molecular and clinical differences between hotspot variants^23,47,48^, we emphasize that K700E-like variants are not identical in our characterization, but rather more similar to each other when compared with a broad range of missense variants across *SF3B1*. Interestingly, we also identify variant A708V in HD6 as displaying a weak splicing phenotype unlike the other K700E-like variants, suggesting that this mutation localized within the cancer hotspot region may act via a distinct mechanism such as disrupting protein folding or through creating a steric clash that does not strongly impact branching point choice. Follow up work is however required to resolve the mechanism.

The scalability of scPE-seq allowed us to screen many variants outside the hotspot region. Among those we found to be transcriptome-altering, we additionally characterized the first splicing phenotypes for T358A, L544P, G915R, A1076V, and A1190E. T358A was particularly interesting as it resulted in a high proportion of retained introns, a splicing defect likely very deleterious to the affected transcripts, and indeed T358A had severe fitness defects. Phosphorylated T358 has previously been shown to contact SNIP1, a component of the trimeric RES complex that binds SF3B1 and is critical for intron definition^49^. Although T358A did not alter binding of an SF3B1 fragment to SNIP1 in an in vitro assay^49^, our results show that within cells this variant severely affects splicing, though the mechanism remains to be investigated. Variants G915R and A1076V differed from both loss of function and K700E-like variants and were not identified by screening on fitness alone. ScPE-seq enabled us to determine that they affected *SF3B1* function and therefore prioritize them for further characterization.

In summary, scPE-seq screening enables unbiased high-throughput assessment of the cellular consequences deriving from the effect of disease-associated variants on protein function. We anticipate that this technology will lead to rapid advancement in variant interpretation and classification across different diseases, ultimately leading to a better understanding of the molecular mechanisms through which they develop.

## Materials and Methods

### Cell culture and HAP1 dMLH1 PE7 cell line

The HAP1 dMLH1 cell line was obtained from Horizon Discovery (HZGHC000343c011) and cultured in IMDM medium (ThermoFisher, cat. 12440053) supplemented with 10% FBS (growth medium). Cells were cultured at 37 °C in 5.0% CO2 and passaged using TrypLE (ThermoFisher, 12604013) around 70% confluence. Cells were frozen in IMDM supplemented with 10% FBS and 10% DMSO (ThermoFisher, cat. J66650.AE).

In order to generate a PE7-expressing cell line, plasmid pFS2031 (pPiggyBac_CAG-PE7-P2A-Blast-BGHpA) was generated by removing the U6-sgRNA_region and PEmax cassette from PB-PEmax (Addgene, 187893) and replacing the latter with PE7-P2A-Blast from pCMV-PE7-P2A-Blast (Addgene, 224122).

The monoclonal HAP1 dMLH1 cell line expressing PE7 was generated by cotransfecting pFS2031 and a plasmid expressing hyperactive piggyBac (pB512: PGK-hyPB-WPRE-BGHpA). First, 400,000 HAP1 dMLH1 cells were seeded into one well of a six-well plate one day before transfection. For transfection, 1.6 μg of pFS2031 and 0.8ug of pB512 plasmids were mixed with 40μl of NaCl 1.5M and 7.2 μl of PEImax (1mg/mL, Polysciences, cat. 24765) reagent in phenol-red–free DMEM to a total of 200uL, vortexed for 10s and incubated for 15 min and then added dropwise to the cells. From two days post-transfection, cells were selected with 10 μg/ml blasticidin. At two weeks post transfection, single cells were sorted into single wells. Fourteen days later, individual clones were tested for haploidy and editing efficiency and the most efficient clone was selected for the experiments in this study. All experiments were performed maintaining blasticidin selection.

### Prime editing library design and cloning

All coding variants affecting *SF3B1* with a maximum size of 1 nt were obtained from ClinVar (accessed in April 2025) and COSMIC (v101) databases, yielding a total of 556 unique variants. For each variant, pegRNAs were designed with PEGG^28^ by allowing a maximum distance of 20 nt between the nicking site and the edit. We kept pegRNAs with PBS lengths of 13 nt, RTT of 15 nt, PBS_GC_content >= 0.35, RTT_GC_content > 0.35, no poly_T terminator, no BsmbI site, and spacer, PBS and RTT self-complementarities below 10, except for the 4 literature controls (N626D, H662Q, K666R, K700E), for which custom PBS and RTT lengths were chosen in order to be able to include pegRNAs with unique spacers targeting these close-by variants. In total we selected 86 pegRNAs with unique spacers (17 synonymous, 3 nonsense, 66 missense) and added 10 intergenic pegRNAs (CRISPick^50^ intergenic spacers), yielding a final library size of 96 unique pegRNAs (Supplementary Table 1). For each library element we added a random stuffer between the polyT and the Gibson right arm, whose length was designed to reach a final DNA fragment length of 300 nt.

Library elements were ordered in an array format as an eblock plate (IDT) and cloned by Gibson assembly into BsmbI-digested pLenti_U6-sgRNA_region-EF1a-mRuby3-3xHA-P2A-Puro as follows: 25 ng of digested plasmid backbone, 2.5 ng of insert, 5μl NEBuilder HiFi DNA Assembly Master Mix (NEB, E2621L) and H_2_O up to 10 μl total reaction. The reaction was incubated for 15 min at 50 °C and transformed into Stbl3 competent cells. Sequence-verified plasmids were normalized to 200 ng/μL and pooled together in equal amounts to form a library.

### Lentiviral Production and Titration

Lentivirus was produced in HEK293T cells that were transfected with PEImax (Polysciences, cat. 24765). First, 6 x 10^5^ HEK293T cells were seeded into one well of a six-well plate one day before transfection. For transfection, 2000 ng total DNA, consisting of a lentiviral vector, psPAX2 (Addgene, cat. # 12260), and pMD2.G (Addgene, cat. #12259) in a 1:2:1.5 ratio, using 7.2 μL of PEImax (1 mg/mL, Polysciences, cat. 24765) was diluted in phenol-red–free DMEM (Thermo Fisher). The transfection mixes were vortexed for 10 s, incubated at room temperature for 15 min and added dropwise to the cells. Transfected cells were incubated for 48 h at 37 °C with 5% CO_2_ before viral supernatants were harvested, spun down for 5 min at 1,000g, and subsequently aspirated into single-use aliquots by snap freezing on dry ice.

Transduction efficiency and multiplicity of infection (MOI) were determined either by Incucyte cell analysis with the AI module (Sartorius) or flow cytometric quantification of mRuby-positive cells on a Guava easyCyte (Cytek Biosciences) and processed using FlowJo v10 (BD Biosciences). For the latter, at each timepoint, live or fixed cells were first gated by forward- and side-scatter (FSC-A and SSC-A) to select cells, followed by singlet gating (FSC-H and FSC-A). The mRuby-positive fraction was defined relative to non-transduced controls collected under identical fixation and acquisition conditions. For MOI estimation, day 2 post-transduction mCherry measurements were used. MOI was calculated using the standard Poisson distribution formula: MOI = -ln(1 - P_mRuby+), where P_mRuby+ represents the fraction of mRuby-positive cells.

### Proliferation Assay of *SF3B1* variants

Cells were seeded at 10^5^ cells/well in a 24-well-plate one day before transduction. Three transduction replicates were performed for each assay. Cells were monitored every 12 hours using the Incucyte targeting a range from 25–63% (MOI < 1) transduction efficiency, and samples were passaged with growth medium. At each timepoint, the percentage of mRuby expressing cells were quantified with the Incucyte AI cell analysis module. Subsequently, LFC values were calculated by taking the log2 of the percentage at the measured timepoint divided by that at the reference timepoint (day 3).

### Fitness screen

Cells were transduced with the pegRNA library with an MOI of 0.05, and from day 2 post transduction to day 19 cells were selected with puromycin (1 mg/mL). Cells were harvested at day 2 and then every other splitting day. Genomic DNA (gDNA) was extracted by resuspending cell pellets in QuickExtract buffer (Home-made) at a final concentration of 1,600 cells/μl and incubating them for 5 min at 65 °C, 5 min at 68 °C, and 10 min at 98 °C. Libraries for next-generation sequencing (NGS) were prepared as described below in ‘NGS library preparation from gDNA’ and sequenced with an AVITI paired-end 300 cycle kit (2x150) with 1,000,000 reads per sample.

Count tables were generated from raw deep-sequencing reads using the quantify target sequence (QTS) tool (https://github.com/plattlab/quantify_target_sequence) for the 86 *SF3B1* variants (66 missense, 17 synonymous and 3 nonsense) and 10 intergenic controls at days 2, 4, 6, 9, 12, 16 and 19, with three replicates each. Library sizes were normalized as the median of ratios on the intergenic controls only^51^. Log2 CPM values were fitted with limma 3.62.1^52^ in R 4.4.3, with design ∼ replicate + day and empirical Bayes moderation with an intensity trend and robust hyperparameters, to estimate each element’s LFC against day 2 and its standard error. For depletion testing, each *SF3B1* variant LFC was tested against the median LFC of the intergenic controls of that day, with the variance between controls added to the variant’s own squared standard error (to account for their spread), using a two-sided t-test. P-values were corrected with Benjamini-Hochberg (BH)^53^ within each day over the missense, nonsense and synonymous elements. Variants with an FDR below 0.05 and with an LFC equal or less than the weakest day 6 nonsense were called depleted.

### Single-cell PE screen

Cells were transduced with the pegRNA library with an MOI of 0.05, and from day 2 post transduction to day 9 cells were selected with puromycin (1 mg/mL). For scRNA-seq, we used the 10x Genomics Chromium Single Cell Gene Expression Flex (RNA templated ligation (RTL)) technology. We harvested cells 4, 6, and 9 days after transduction, as well as 9 days after an independent transduction. Across the four samples, approximately 2 million cells were fixed using GEM-X Flex Sample Preparation v2 Kit (PN-1000781) and stored at -80°C. Samples were later processed following the GEM-X Flex + CRISPR Workflow (user guide CG000786 and technical note CG000814). Approximately 300,000 cells per sample were hybridized with GEM-X Flex Human Transcriptome Probe Kit and CRISPR custom probes (**Supplementary Table 7**). After counting and resuspension, 120,000 cells were loaded in each of four GEM wells on a single GEM-X FX Chip, with each sample corresponding to a different GEM well. Sequencing libraries were generated following the User Guide (CG000786). Illumina-compatible libraries were converted by PCR amplification with Ultima-compatible adapters and sequenced on a single wafer (7.2 billion reads) by Psomagen.

### Single-cell RNAseq data analysis

#### Data processing

Sequencing libraries were processed with cyto^54^ (v0.4.0). For the guide-capture libraries the geometry was adapted to the expected read architecture (the first 23 nt of read 2 were skipped and a 10 nt constant anchor was required immediately upstream of the 19 nt protospacer). Across the four samples (one per GEM well), 93.0 to 93.4 % of gene expression reads and 92.5 to 93.3 % of guide-capture reads were mapped.

pegRNA identities were assigned per barcode using the cyto implementation of geomux. Using default settings, of 340,199 to 406,272 barcodes per sample, 104,646 to 157,410 were testable and 83,386 to 147,676 were assigned at least one pegRNA. Cells were labelled unassigned if they carried no assignment, as intergenic controls if all assigned pegRNAs were intergenic, with the pegRNA identity if they carried exactly one assigned pegRNA, and as multiply assigned otherwise.

Per-cell quality metrics were computed with Scanpy^55^ (v1.11.2). Cells with more than 20% mitochondrial counts or whose total counts or detected-gene numbers fell more than five median absolute deviations from the sample median were discarded. Cells were further required to have at least 3,000 total counts and at least 2,000 detected genes, both thresholds chosen by inspection of the per-sample metric distributions and applied identically to all samples. Doublet detection was performed with Scrublet^56^ at an expected doublet rate of 0.06 per sample; no cells were flagged as doublets. Genes were retained per sample if detected (≥ 1 UMI) in at least 2.5% of that sample’s QC-passing cells, irrespective of pegRNA assignment. This reduced the 19,068-gene panel to between 11,861 and 12,200 genes per sample. Because the per-sample filter selected slightly different gene sets, the four objects were harmonized onto the union of their retained genes, comprising 12,301 genes. Counts were normalized per sample to a fixed library size of 10,000 counts per cell and log(1+x)-transformed. All downstream analyses were restricted to cells with exactly one assigned pegRNA and labelled either with a targeting pegRNA or as an intergenic control. This gave 28,694, 29,494, and 30,255 cells at day 4, day 6, day 9, and 35,147 cells in the held-out day-9 replicate, each spanning the 86 targeting pegRNAs together with the pooled intergenic control group.

#### Identification of edited cells

Cells were classified with Mixscape^30^ as implemented in pertpy^57^ (v0.10.0). Mixscape was applied independently to each sample, using the cells with exactly one pegRNA assigned, and intergenic cells as controls. The perturbation signature of each cell was computed by subtracting the mean of its 20 nearest intergenic cells from its expression. Cells were then classified using a minimum of 5 differentially expressed genes, an LFC threshold of 0.3, and 10 fitting iterations. Each pegRNA-assigned cell was labelled either perturbed (with a detectable transcriptional effect), or unperturbed (control-like transcriptome). Mixscape perturbed and unperturbed labels are used throughout the analyses described below.

#### Variant-level significance testing

For each timepoint (d4, d6, d9) we tested whether individual variants induced a detectable transcriptome-wide shift using the energy-distance test (E-test) implemented in scPerturb^29^. Cells were embedded in the top 50 principal components (PC) computed across all genes. For every variant represented by ≥ 20 cells, we computed the energy distance (E-statistic, based on squared-Euclidean distances) between its cells and the non-targeting intergenic control cells in PC space, and assessed significance by a Monte-Carlo permutation test with 10⁴ random reassignments of perturbation labels. Per-timepoint p-values were adjusted across variants using the BH procedure^53^, and variants with an adjusted p < 0.05 were called as having a significant transcriptomic effect.

#### Variant-level depletion quantification

To quantify depletion of variant-carrying cells over time, the number of single-pegRNA cells for each pegRNA was divided by the number of intergenic control cells in the same sample. The change in abundance from day 4 to later timepoints was expressed as the log2 ratio of this normalized abundance between days so that negative values indicate depletion of variant-carrying cells relative to control cells.

#### Differential expression testing

Differential expression (DE) was computed per pegRNA against the pooled intergenic control cells of the same sample with the Wilcoxon rank-sum test implemented in Scanpy^55^, on the log-normalized matrix. P-values were corrected across genes within each pegRNA-by-sample test by the BH procedure^53^, and genes with an adjusted p-value below 0.05 were called differentially expressed. Two DE arms were run for every sample. The first compared all single-pegRNA cells of a given pegRNA against all single-pegRNA intergenic control cells. The second compared only Mixscape perturbed cells of that pegRNA against intergenic control cells. A pegRNA was tested only where at least 10 cells were available in the relevant arm. Screen analyses (**Fig. 1-2**) used differential expression computed from Mixscape perturbed cells only. The comparison with total RNA-seq (**Fig. 3d**) used differential expression computed from all single-pegRNA cells, as bulk RNA-seq incorporates both edited and unedited cells.

#### Cell-cycle scoring

Cell-cycle phase was scored using the standard human marker sets of 42 S-phase and 54 G2/M genes^58^.

#### Transcriptional program analysis

The effect of variants on the transcriptome was analyzed using consensus NMF^31^ (cNMF v1.7.1). Raw gene expression counts from the single-pegRNA cells of day 4, day 6 and day 9 were preprocessed with cNMF’s default settings: the 5,000 most overdispersed genes (selected on TPM-normalized expression) were retained, and each gene’s raw counts were scaled to unit variance across cells. Fifty replicates were run at each program number K over a grid from 2 to 60, and K = 15 was chosen at a local maximum of silhouette-based stability^31,59^. Consensus spectra were averaged after discarding replicates in low-density regions of spectra space (density threshold 0.35), yielding the usage matrix H of 88,443 cells by 15 programs with rows normalized to sum to one, and the loading matrix W (15 programs by 5,000 genes). Programs were annotated based on cNMF gene-spectra scores, a signed and scale-free measure of each gene’s association with each program obtained by regressing z-scored gene expression on program usage (H) across all cells. For each program, spectra-score ranked genes were tested by pre-ranked GSEA (GSEApy)^34,60^ against three MSigDB v2023.2 libraries^61,62^: GO Biological Process and Molecular Function^63^ Hallmark^64^, and Reactome^65^. The same settings were used for all libraries: score-weighted running sum, no gene cutoff, 1,000 permutations, gene-set size 5–500, significance at FDR q < 0.05. Significant terms were ranked from most to least significant per program. A significant GO or Reactome term was removed if a more significant term with the same NES sign was hierarchically connected to it and covered at least 80% of the first term’s leading-edge genes. Each program was labelled manually based on inspection of its top 10 positive-NES non-redundant terms per library.

To identify perturbations regulating each program, program usage H was standardized per program across cells (zero mean, unit variance) and regressed on perturbation status within each timepoint. For each variant-timepoint pair *k*, the ordinary least-squares model^66^

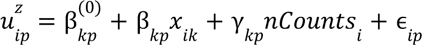

was fitted separately for each program *p* = 1,…,15. Here 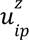 is the standardized usage of program *p* in cell *i*, *x_ik_* is 1 for Mixscape perturbed cells of *k* and 0 for control cells, and *nCounts_i_* is the total counts of cell *i*. Depth (total counts) was included because program usage is sensitive to it. 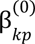 is the intercept, γ*_kp_* the depth coefficient and ɛ*_ip_* the residual. The coefficient β*_kp_* is the depth-adjusted difference in mean usage of program *p* between the Mixscape perturbed cells of *k* and the intergenic control cells of the same timepoint, expressed in standard deviations of program *p* usage across all cells. The aggregate vector across programs β*_k_* = (β*_k_*_1_, …, β*_k_*_15_) forms the effect profile (β profile) of pair *k*. Tests required at least 10 Mixscape perturbed cells for the perturbation and 15 control cells at that timepoint, and p-values for β*_kp_* were corrected across all timepoint-by-perturbation-by-program tests by the BH procedure^53^, with adjusted p < 0.05 called significant.

#### Variant clustering

Variant-timepoint pairs which altered the usage of at least one program significantly were grouped using consensus clustering^35^: cells were subsampled 1,000 times to random subsets of 70% of the cells per variant and control condition and the β profile (β*_k_*) was re-estimated for each variant-timepoint pair *k*. Pairs were then clustered hierarchically by average linkage on the distance 1− r where *r* is the Pearson correlation of the β profiles of two pairs. Cluster membership was established by cutting the hierarchical tree into 2 to 12 clusters (fcluster, maxclust criterion^67^) and using the cut with the highest mean silhouette^59^. Subsampling rounds were aggregated by calculating the co-clustering frequency of every two variant-timepoint pairs, defined as the proportion of subsampling rounds in which the two pairs were members of the same cluster. Consensus clusters were defined by complete-linkage hierarchical clustering on 1-co-clustering frequency, cut at 0.1 (co-clustering threshold *t* = 0. 9), meaning that two members of a cluster were co-clustering in at least 90% of the subsampling rounds. The separation of the resulting consensus clusters was quantified by the mean silhouette width of their members on the 1− r distance between β profiles, and compared with that of 10,000 random groupings of the same sizes drawn from all variant-timepoint pairs with at least one significant program.

#### Held-out replicate

A day-9 biological replicate was held out from the cNMF factorization and served as validation. Its cells were subjected to the identical QC, pegRNA assignment, preprocessing, Mixscape responder identification and cNMF preprocessing steps as the cells of the main library. For cNMF’s variance scaling, the per-gene standard deviations of the main library cells (days 4, 6 and 9) were used. The replicate cells were projected onto the fixed cNMF consensus programs and normalized to sum to one as was done for the main library. Projected usage was standardized with the mean and standard deviation of the main library, so that effects are on the same scale. The same regression was then fitted to the replicate’s Mixscape perturbed cells and intergenic controls for variants with at least 10 perturbed cells, with BH correction across the replicate’s tests. Replication was assessed on all 11 variants that were tested in both the main library day-9 and the replicate library sample (at least 10 Mixscape perturbed cells). Replication of individual variant effects was assessed as the Pearson correlation of β’*s* between the two libraries, over all 165 variant x program pairs and over the day-9 hits and per program across the 11 variants. The replication of full variant-effect profiles was assessed by correlating the variants’ 15-program β profiles within each library and comparing the two correlation matrices with a one-sided Mantel test^36^.

### Arrayed validation experiments

HAP1 dMLH1 PE7 were seeded in triplicate with 10^5^ cells/well in 24 well-plates. Individual pegRNAs were delivered to cells in the same lentiviral vector used for the proliferation assay and screens. MOI of the transduced cells were confirmed at day 2 and subsequently cultured on 1 mg/mL puromycin-supplemented growth medium.

For deep-sequencing validation, gDNA was extracted by resuspending cell pellets in QuickExtract buffer (Lucigen, QE09050) at a final concentration of 1,600 cells/μl, followed by an incubation of 5 min at 65 °C, 5 min at 68 °C, and 10 min at 98 °C. NGS libraries were prepared as described in ‘NGS library preparation from gDNA’ and sequenced with an AVITI paired-end 300 cycle kit (250,50) with 1,800,000 reads per sample. Sequencing data were analyzed with CRISPResso2^37^ using the HDR quantification mode by providing expected editing products. In all experiments, samples with fewer than 3,000 aligned reads were excluded from the analysis.

For total RNA sequencing, cells were harvested at day 6 in 100uL of DNA/RNA shield (Zymo, #R1100) and RNA was extracted using Zymo Quick-RNA 96™ Kit (Zymo, #R1053). RNA concentration was measured on Qubit and RNA quality was measured on TapeStation (RNA screen tape, Agilent Technologies), all samples had a RINe = 10. Total RNA day 6 samples were prepared with Illumina Stranded Total RNA Prep with Ribo-Zero Plus Kit with 150 ng total RNA input per sample, and sequenced with AVITI (PE125 or PE150) at a coverage of ≥100M reads per sample.

### NGS library preparation from gDNA

Amplicons for deep sequencing were generated using a two-step PCR protocol to attach Illumina adapter sequences and dual indexes. Each Round-1 PCR reaction was performed in 25 μL reactions using KAPA HiFi HotStart ReadyMix (Roche) with 9.5uL gDNA input per reaction, and 0.5 μM primer concentrations. Round 1 (locus-specific amplification) cycling conditions: i) initial denaturation – 95 °C for 3 min; ii) 30 cycles through 98 °C for 15 s, 65 °C for 15 s, and 72 °C for 30 s; and iii) final extension – 72 °C for 2 min. Round-1 specific primers are reported in **Supplementary Table 8**. PCR products were cleaned-up with SPRI beads using a one-sided selection (1.2 bead ratio). DNA quantification was performed with the Qubit Flex dsDNA HS kit.

Round-2 (indexing and adapter addition). Reaction size 20 μL, with 0.4 μM primer concentration. Cycling conditions: i) initial denaturation – 95 °C for 3 min; ii) 8 cycles through 98 °C for 15 s, 60 °C for 30 s, and 72 °C for 30 s; and iii) final extension – 72 °C for 30 sec. Samples were pooled based on size and cleaned up by column, and gel extracted (E-Gel EX 2% agarose). Round-2 indexing primers are reported in **Supplementary Table 8**.

### Total RNA-seq analysis

#### Total RNA-seq alignment

All total RNA-seq analyses were run with Snakemake 9.25.1^68^, with one pinned conda environment per tool. Total RNA-seq reads (125 nt, with eight libraries topped up at 150 nt) were aligned separately by library and read length using STAR 2.7.11b^69^ to GRCh38 with GENCODE 46 in two-pass mode, the second against an index with the first pass junctions of all libraries (at least 3 unique reads in one library). Alignments from different read lengths were merged per library with samtools 1.21^70^. One low yield library (I641I, replicate 3) was excluded from downstream analysis.

#### Editing efficiency

Reference and edited alleles were counted at each of the 16 intended *SF3B1* edit sites using samtools mpileup (mapping quality 30 or higher, base quality 20 or higher, no BAQ, no depth cap). At each editing site, the edited allele fraction was calculated as the number of reads with the edited base divided by the number of reads with either the edited or the reference base. Each arrayed sample was counted at its expected edit site as well as all others; counts at the other sites served as a check for sample swaps and off-target effects.

#### Total RNA-seq differential expression

STAR gene counts were analysed with edgeR 4.4.0^71^ following the ARMOR edgeR template^72^, with a quasi likelihood fit^73^ and design ∼ 0 + condition + replicate, where condition is the SF3B1 edit or intergenic control and replicate the preparation plate. Each edit was compared to the mean of the two intergenic controls. Genes with an FDR < 0.05 were called differentially expressed.

#### Total RNA-seq differential splicing

rMATS-turbo 4.3.0^38,74^ was run with --novelSS, --variable-read-length and --cstat 0.05 against a single event set discovered over all libraries. Each *SF3B1* edit was tested against the six control libraries pooled. Filtered-in events required at least 20 junction reads in every replicate of both groups, and a 95th percentile PSI across libraries of at least 0.05 and a 5th percentile of at most 0.95. Differential splicing events (DSEs) were called based on a FDR below 0.05 and |dPSI| of 0.1 or more. Gained acceptors were defined as A3SS events with the alternative (variant-high) 3’ splice site 10 to 30 nt from the canonical (control-high) 3’ splice site^16^. Sashimi plots were plotted using rmats2sashimiplot 4.0.0 read counts.

For differential testing, rMATS thresholds were calibrated against the two intergenic controls tested against each other. To do so, a grid of cstat (0.0001 to 0.2), |dPSI| (0.05 to 0.25) and read support (0 to 40) was explored, selecting the setting (cstat 0.05, at least 20 reads per replicate, |dPSI| 0.1) where no A3SS events were called between the controls. To rule out the potential bias of varying read lengths, every contrast was rerun on the 125 nt reads alone, selected by read group, and called events were compared between the two runs.

#### Public cohorts

Junctions and *SF3B1* mutation status of 74 uveal melanomas from Alsafadi et al.^16^ were downloaded from ArrayExpress E-MTAB-4097. TCGA splicing was quantified with SplAdder^42^ as served by Oncosplicing^43^. TCGA *SF3B1* mutations and E902K junctions, with junctions of four other splicing factors as background (U2AF1, SRSF2, RBM10, FUBP1), were extracted from Tables S2 and S3 of Seiler et al.^21^ Coordinates were lifted to GRCh38 with UCSC liftOver^75^ when applicable.

#### Total RNA-seq expression similarity metrics

Log2 counts per million (CPM) were calculated from STAR gene counts, using total counts as library size and a prior count of 2. Expression changes of each *SF3B1* edit were taken as the difference between its mean log2 CPM and the intergenic controls. Because both intergenic controls were used in every comparison and to avoid false correlations arising from a common reference, pairwise Pearson correlations between edits were calculated with one edit referenced to the chr10 control and the other to the chr6a control, then averaged over the two assignments. Only differentially expressed genes (FDR < 0.05) in at least two edits were included. Edits were clustered by average linkage on 1 - r (Pearson).

Concordance between the scPE-seq screen and total RNA-seq was assessed over the 796 genes differentially expressed (FDR < 0.05) in at least one edit in both experiments. Log2 fold changes of each screen edit were correlated (Spearman) with those of each bulk edit. In addition, the genes differentially expressed in both experiments were counted per edit, and the percentage changing in the same direction was reported.

Tumors of the TCGA cohorts with a single *SF3B1* missense somatic mutation were grouped by amino acid change and cohort. Groups with fewer than three carriers were discarded. To ensure good *SF3B1* mutation representation, only events with a PSI value in at least ten *SF3B1* wild type (non-mutated) tumors and in all carriers (for cohorts with fewer than ten carriers) or at least in ten carriers (if larger) were kept. An event was considered altered at a mean PSI difference of at least 0.1 between carriers and wild type tumors. The R625 and K666 uveal melanomas of Alsafadi et al. were compared with the wild type tumors of that cohort in the same way, using competing acceptor pairs. Events called in each edit were then matched by genomic coordinates to the altered events of each group, restricted to events quantified in both datasets, and overlaps were tested with a hypergeometric test (FDR < 0.05). For each public dataset, we calculated the fraction of gained acceptors upstream of their competing acceptor (Wilson intervals, Fisher’s exact test) and compared it with the in-house data.

#### Total RNA-seq splicing similarity metrics

PSI values per library were calculated from rMATS inclusion and skipping junction counts, normalized by their effective length. Delta PSI (dPSI) was the mean PSI of an edit minus the mean PSI of the intergenic controls. Edits were compared by Pearson correlation of dPSI over all events called in at least two edits and clustered as for similarities in gene expression.

For each *SF3B1* variant, we calculated the percentage of A3SS events among its called events. Among called A3SS events with acceptors 10 to 30 nt apart, we also calculated the percentage gaining the upstream acceptor for variants with at least five such events. Missense edits inside and outside HEAT domains 4 to 7 were compared with a Wilcoxon rank-sum test. Gained acceptors were classified as annotated if present in GENCODE 46 and as novel otherwise.

#### Total RNA-seq comparison of gene expression and splicing

For each *SF3B1* variant and splicing event type, we tested the enrichment of DEGs (FDR < 0.05) among genes with DSEs using a Mantel-Haenszel test. Given that splicing calls increase with expression and the number of splicing events tested per gene, the test was stratified by expression decile and the number of tested events. P-values were corrected over edits using BH. Only genes tested by both edgeR and rMATS were included.

#### Structural data

Structural features were calculated or extracted from the cryo-EM structure of the human SF3b core bound to an intron and the U2 sRNA (PDB 9K1R)^76^. The 20 HEAT repeats ranges and numbering follow Cretu et al.^14^, with repeats 4 to 7 spanning residues 606 to 758. For each edited residue, we calculated the minimum distance between any of its atoms and the branch point adenosine, the U2 snRNA, or the pre-mRNA. Burial was reported as the number of C-alpha atoms within 10 A of the C-alpha of the residue.

## Data and code availability

Code is available on github: https://github.com/plattlab/platt_sf3b1_prime_editing Raw and processed data are available at GEO with accession GSE351898.

## Acknowledgements

We thank F. Schmidt for generating PE7 plasmid and S. Lagler for sorting assistance. We thank C. Beisel, E. Burcklen, I. Nissen, K. Eschbach, M. Feldkamp and T. Schär from the Genomics Facility Basel for assistance in Illumina sequencing and total RNA library preparation. We thank all members of the Platt lab for feedback and discussions. We thank the Psomagen team for assistance with Ultima sequencing. The results published here are in part based upon data generated by the TCGA Research Network.

## Author contributions

M.G. and R.J.P. conceptualized and designed the experiments. M.G. performed all experiments, with guidance and experimental support from A.M. M.G. and R.F. designed the pegRNA library. A.M. analyzed the proliferation assay. I.M., A.M., M.G., and R.F. analyzed the dropout screen. M.G. analyzed the editing efficiency experiment. R.F. and F.H performed the pre-processing and quality-control of the single-cell data. F.H. conceived the analytical framework and analyzed the single-cell data. I.M. analyzed the total RNA-seq data and related public data and integrated results across modalities. All authors contributed to the interpretation of the results. M.G. and A.S. led and R.J.P supervised the project. A.M., F.H, and I.M. prepared the Figures with guidance from A.S. and R.J.P. A.S. and R.J.P. wrote the manuscript with contributions from all authors. I.M. and M.G. prepared the GEO submission and curated the code.

## Funding

A.M., A.S., F.H., I.M., M.G., R.F., and R.J.P. are supported by the Simons Foundation Autism Research Initiative, Helmut Horten Foundation, Swiss National Science Foundation, Swiss Cancer Research Foundation, Basel Research Centre for Child Health, European Research Council, ETH Zurich, Chan Zuckerberg Initiative, National Centres of Competence Molecular Systems Engineering, Personalized Health and Related Technologies, Fondazione Gelu, and the Fickel Family Foundation.

## Competing interests

The authors declare no competing interests.

## Declaration of generative AI and AI-assisted technologies in the writing process

The authors used AI coding agents (Claude (Anthropic), ChatGPT (OpenAI)) to assist with software development and implementation of data analysis, and to help with integrity checking results in the manuscript. All results were produced by running the data analysis workflow on experimental data, and the authors reviewed and verified all code and results. The authors wrote and reviewed the manuscript and take full responsibility for the software and the published text.

---

**Extended Data Figure 1.**
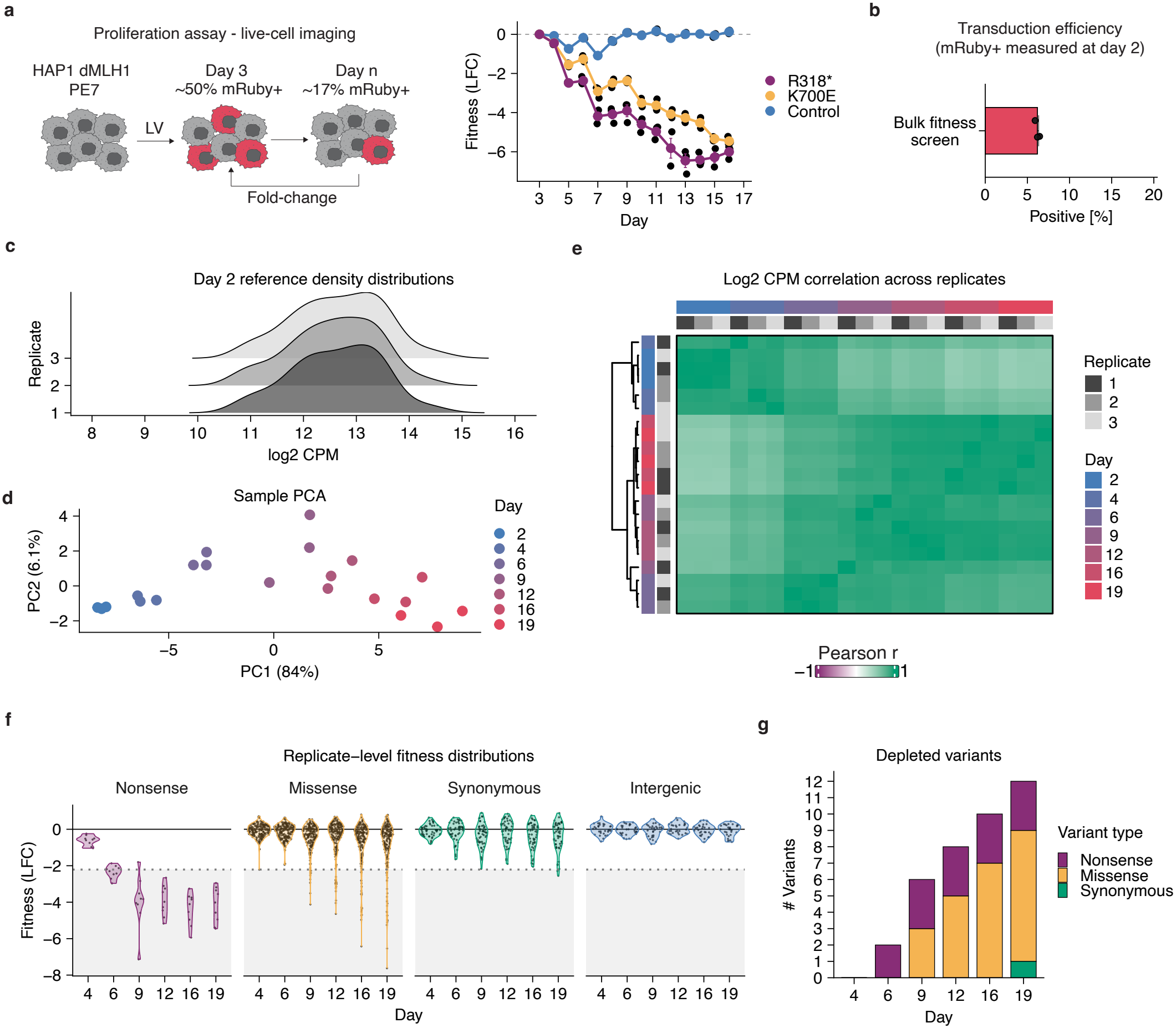
Variant effects on cellular fitness in arrayed and screening context. **a.** Schematic of the competitive proliferation assay (left panel) and live-cell imaging results (right panel), where fitness represents the log2 fold-change (LFC) of the mRuby-positive populations at each timepoint against the day 3 reference. Fitness curves are shown for intergenic control (blue), R318* nonsense (purple), and K700E missense (yellow) pegRNAs over a course of 18 days post-transduction with lentivirus (LV). **b.** Replicate (point) and mean (bar) transduction efficiency of the pegRNA library for the bulk fitness screen measured on day 2. **c.** Density distribution of day 2 log2 counts per million (CPM) for each fitness screen replicate. **d.** Principal component analysis (PCA) across timepoints of the fitness screen, showing that the first component (PC1) captures temporal effects and explains 84% of the total variance. **e.** Correlation heatmap of log2 CPM values across replicates and timepoints. **f.** Replicate LFC distribution of pegRNAs per variants across timepoints, stratified by variant type: nonsense, missense, synonymous, and intergenic. Dotted line represents the LFC threshold at day 6 from the least depleted nonsense variant and the gray highlighted region reflects depletion phenotype. **g.** Stacked overview of depleted variants (below LFC threshold, FDR < 0.05) at different timepoints.

**Extended Data Figure 2.**
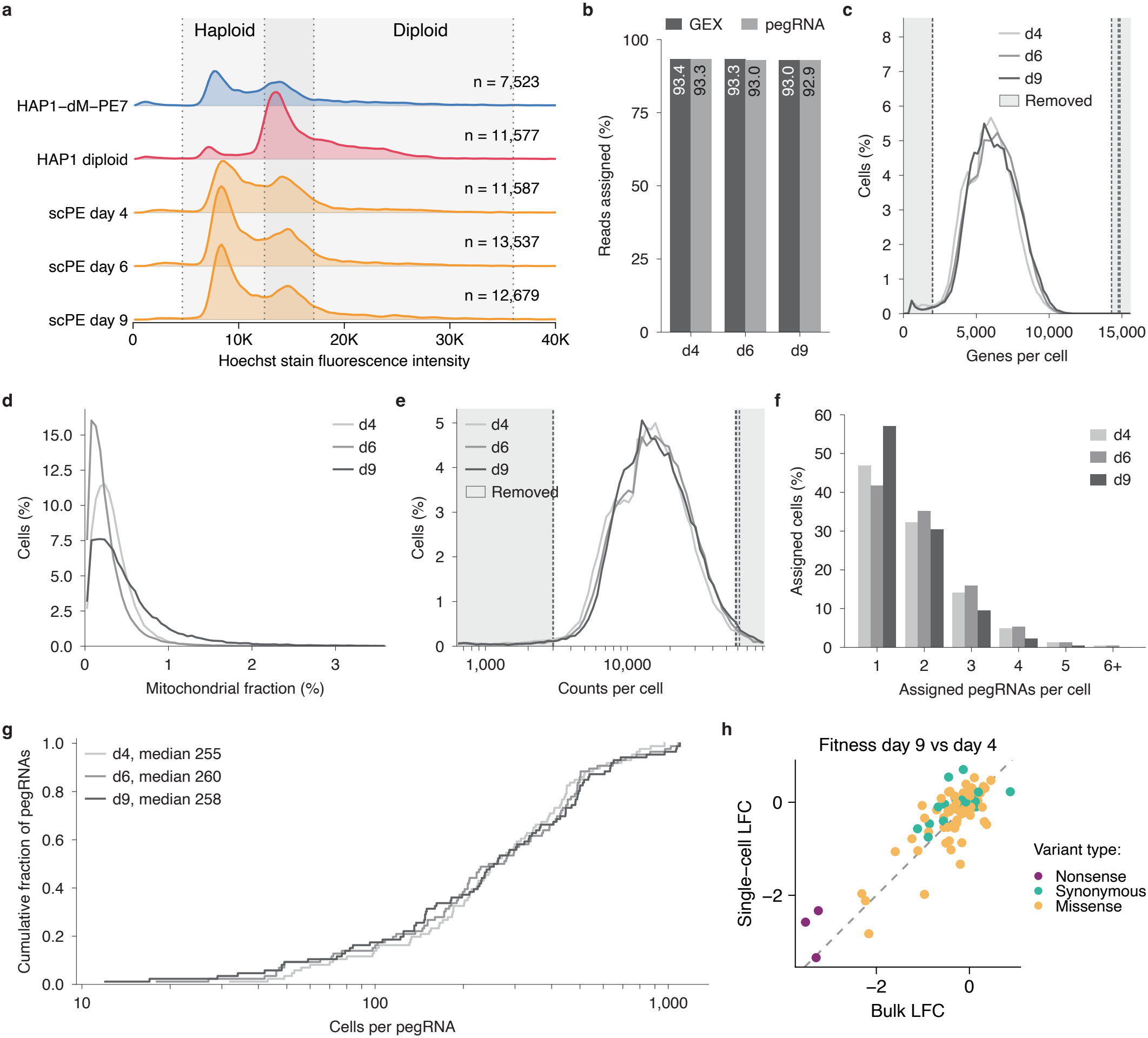
Quality control of single-cell PE Perturb-seq (scPE-seq) screen. **a.** Flow cytometry distributions of Hoechst DNA stained fluorescence intensity for the parental HAP1 dMLH1 PE7 cell line, a diploid control, and the scPE-seq screen timepoints. Dashed gray lines indicate intensity ranges for haploid and diploid DNA content. The number of cells (n) is indicated. **b.** Percentage sequencing reads assigned to a valid cell barcode and gene expression (GEX) or pegRNA probe. **c-e.** Distribution of the number of genes detected (c), the mitochondrial fraction (d), and the UMI counts (e) per cell. Dashed gray lines denote filtering thresholds: fixed lower bounds and per-day upper bounds (+5 median absolute deviations) for genes per cell (c) and UMIs per cell (e). The 20% mitochondrial-fraction threshold in panel d lies beyond the axis range. **f.** Number of unique pegRNAs assigned per cell, as percentage of cells with at least one assigned pegRNA. **g.** Cumulative distribution of the number of single-pegRNA-assigned cells per variant pegRNA. **h.** Direct variant comparison between scPE-seq and bulk fitness screen LFC values of day 9 against day 4. Days 4, 6, and 9 are denoted as d4, d6, and d9, respectively.

**Extended Data Figure 3.**
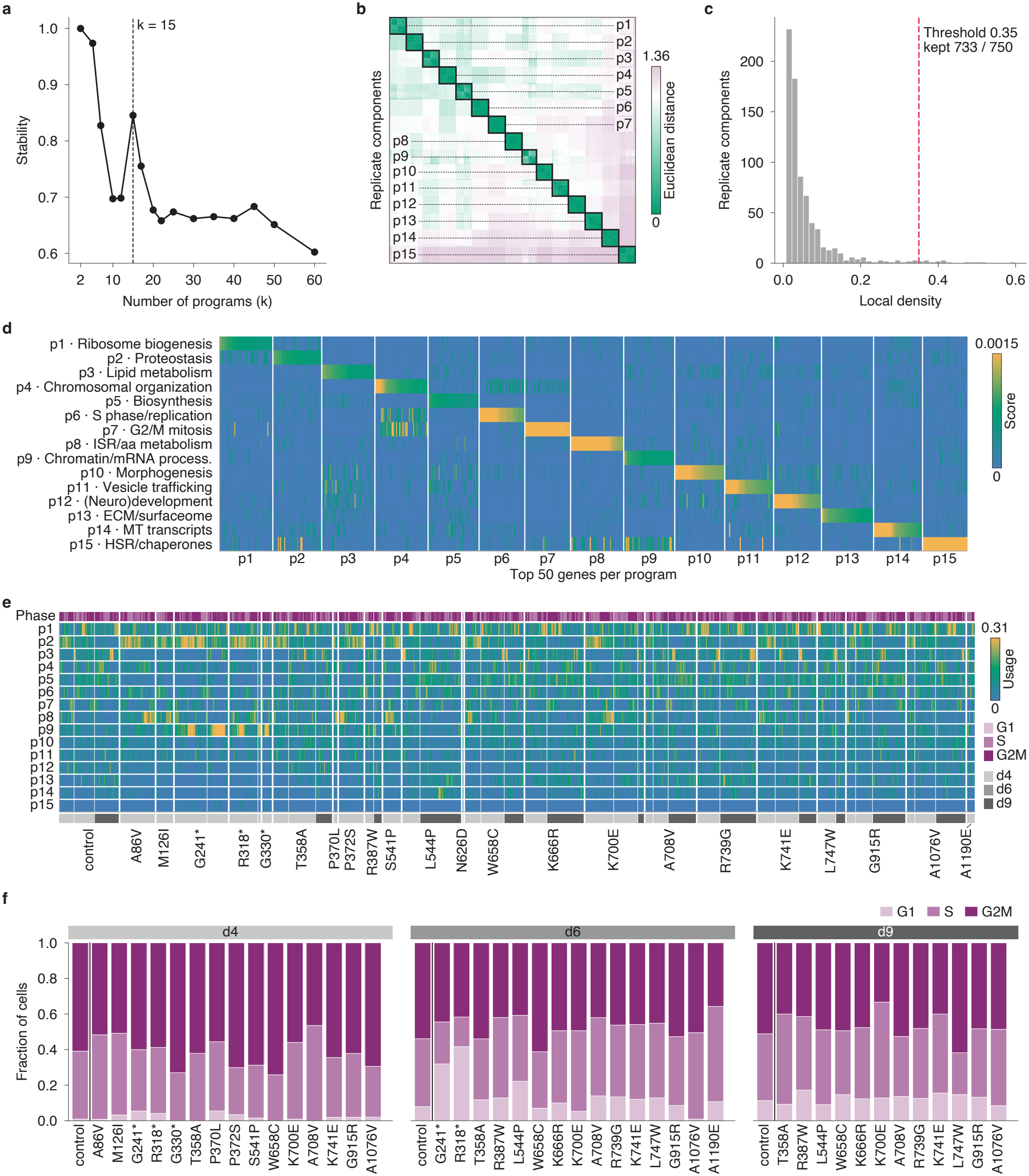
cNMF program discovery and stability. **a.** cNMF stability: silhouette score of the clustered replicate spectra across 50 replicate factorizations per number of programs (k). **b.** Pairwise Euclidean distances between the L2-normalized replicate spectra at k = 15 that passed the local density filter, ordered by average linkage clustering. Outlined blocks show the components merged into the 15 consensus programs. **c.** Local density of the 750 (50 replicates x 15 programs) replicate components (mean distance to the 15 nearest components). Components above the threshold of 0.35 (red dashed line) were discarded before averaging into consensus programs. **d.** Gene-spectra scores of the top 50 genes of each program (columns) in all 15 programs (rows). Color scale capped at the 98th percentile of the absolute score. **e.** Program usage of Mixscape perturbed cells and controls (up to 200 cells sampled per variant). The color denotes the fraction of a cell’s total usage with the scale capped at the 99th percentile. The top strip shows each cell’s cell-cycle phase (purple shades) and the bottom strip its day (gray shades). **f.** Cell-cycle phase composition of the Mixscape perturbed cells of each variant and control cells. Days 4, 6, and 9 are denoted as d4, d6, and d9, respectively.

**Extended Data Figure 4.**
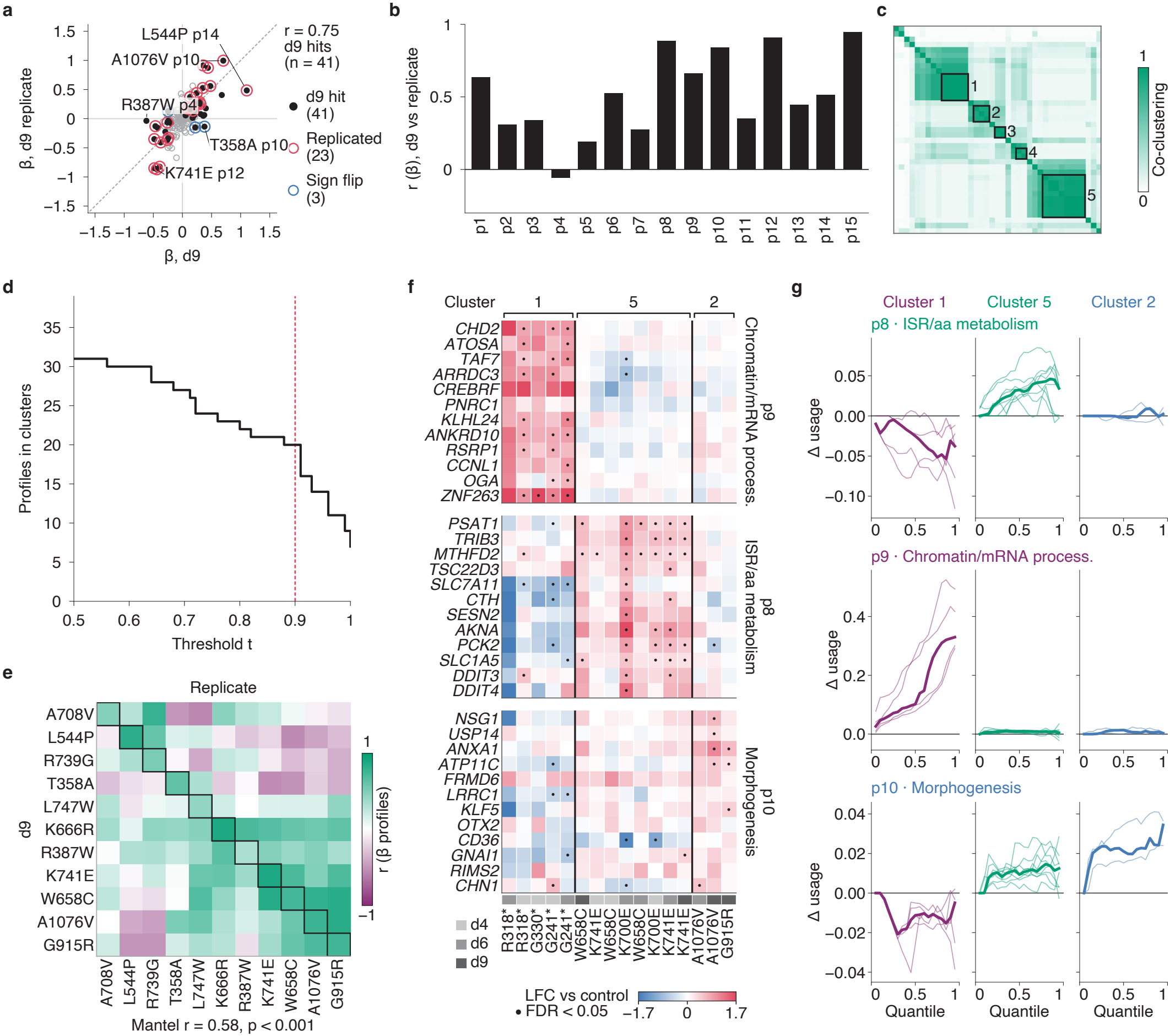
Replication of program effects, stability, and gene-level signatures of variant clusters. **a-b.** Replication in a held-out day 9 library that was not used to train cNMF. Cells were projected onto the fixed programs by non-negative least squares using cNMF’s preprocessing and regressed as for day 9. β at day 9 against β in the replicate library for the 165 variant × program pairs tested in both (**a**). Filled points denote day 9 hits (FDR < 0.05); red rings mark hits that replicated in the held-out library (FDR < 0.05, same sign) and blue rings mark hits with the opposite sign in the replicate library. r denotes the Pearson correlation over the 41 day-9 hits (r = 0.62 over all 165 pairs). Per-program Pearson correlation between day 9 and replicate β across the 11 variants tested in both libraries (**b**). **c.** Variant profile co-clustering over 1,000 random subsamples of 70% of cells. In each sample the β profiles, the vectors (β_1_, …, β_15_) of each variant-day combination’s effect on the 15 programs, were re-estimated and variants were clustered hierarchically by average linkage on the distance 1− r with *r* being the Pearson correlation of β*_k_* between profiles. The color shows the fraction of subsampling rounds in which each pair of profiles was assigned the same cluster membership. Black outlines denote consensus clusters in which every variant pair is co-clustered in at least 90% of subsamples. **d.** Number of profiles assigned to consensus clusters as a function of co-clustering threshold *t*. The dashed line denotes the cut-off (t = 0.9) used in Fig. 2. **e.** Replication of variant effect similarity in a held-out day 9 (d9) library. Pearson correlation between the β profiles (β_1_, …, β_15_) of the 11 variants that were testable in both the day 9 and the replicate day 9 library: within day 9 (lower triangle), within the replicate library (upper triangle). Correlations between the same variants across the two libraries are shown on the diagonal. Mantel r compares the two triangles. One-sided p-values were computed from 20,000 permutations of the variant labels. **f.** Differential expression of the 12 genes with the highest gene-spectra scores of p9, p8 and p10 in the variant-day profiles of the members of clusters 1, 5 and 2 from panel c. The color denotes the LFC between the profile’s Mixscape perturbed cells and day-matched control cells. Dots mark FDR < 0.05 in Wilcoxon rank-sum tests. The bottom strip shows day (gray shades). **g.** Per-cell usage of p8 (ISR/aa metabolism), p9 (chromatin/mRNA processing) and p10 (morphogenesis) in clusters 1, 5 and 2 from panel c. Each curve is the difference between usage percentiles (5th to 95th) of a cluster’s Mixscape perturbed cells and day-matched controls. Thin lines show individual variant-day profiles and thick lines show the median across the cluster’s profiles. Usage is the fraction of a cell’s total program usage.

**Extended Data Figure 5.**
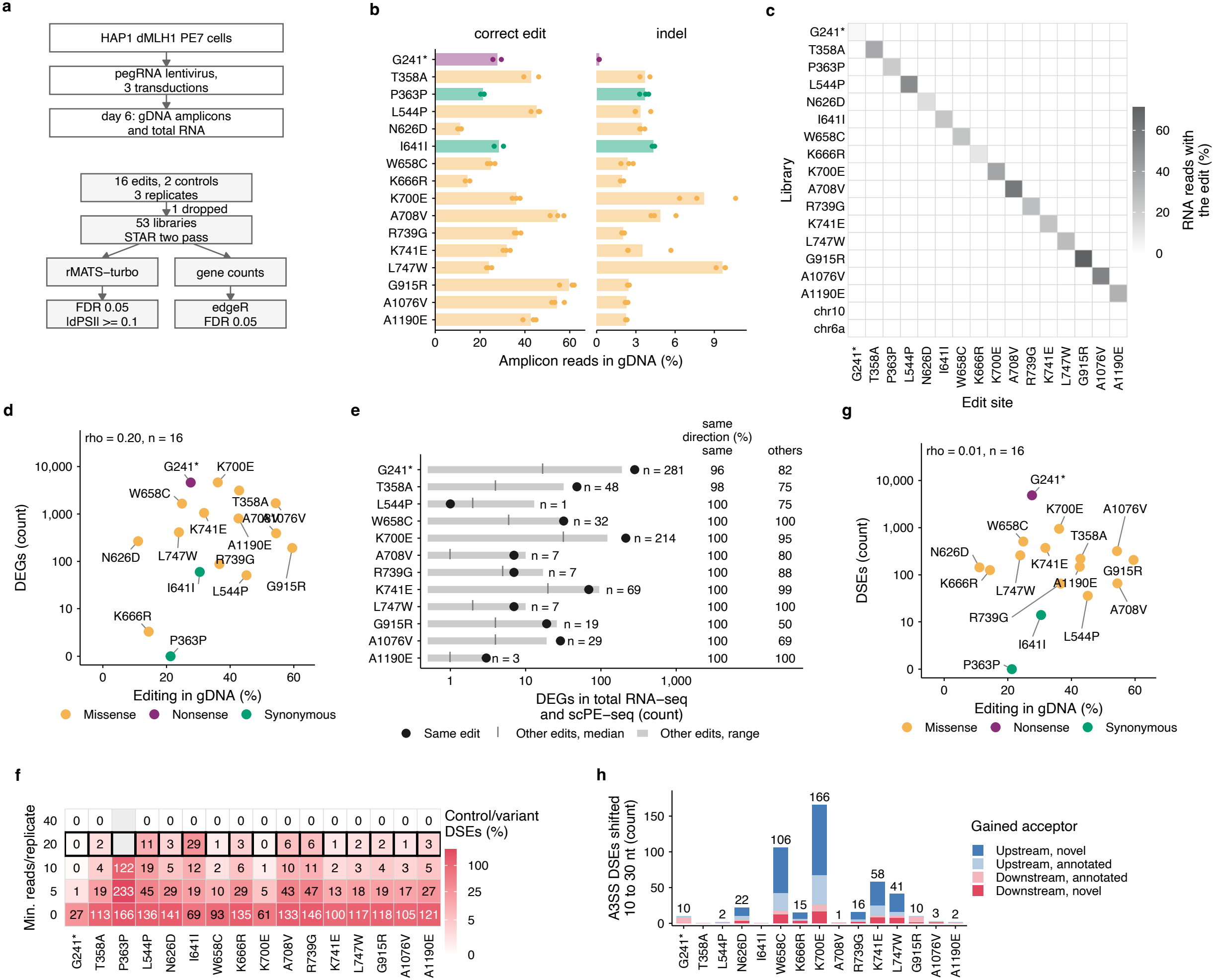
Editing, screen concordance, and acceptor usage of arrayed-tested *SF3B1* variants. **a.** Experimental and analysis workflow. **b.** Correct PE-mediated edits and indels in genomic DNA amplicons at day 6, quantified with CRISPResso2. Dots represent three replicates and bars represent means per variant, colored by variant type. **c.** Percentage of RNA reads with each edit (columns) in libraries from each variant; chr10 and chr6a are intergenic controls. **d.** Number of DEGs *vs* edited alleles in genomic DNA (Spearman rho), colored by variant type. n is the number of variants. **e.** DEGs in both total RNA-seq and scPE-seq. Dots and n indicate the shared number across platforms for the same variant; ticks and gray bars represent median and range of number of DEGs shared with other variants. Right, genes changing in the same direction (%); gray, median across other variants. **f.** Minimum reads per replicate for DSE calling. The cells indicate the number of DSEs between intergenic controls (chr10 vs chr6a); the fill indicates the percentage relative to the number of called DSEs per variant, at FDR < 0.05, |dPSI| ≥ 0.1, and excluding events that are almost always skipped or included across libraries (95th percentile PSI < 0.05, 5th percentile PSI > 0.95). The threshold used is outlined. Gray: no DSE in the variant. **g.** Number of DSEs *vs* edited alleles in genomic DNA (Spearman rho), colored by variant type. n is the number of variants. **h.** Direction of acceptor shifts for A3SS events with gained acceptors 10 to 30 nt from canonical acceptor. Colors indicate whether the gained acceptor is upstream- (blue) or downstream- (red) shifted, and whether the acceptor is novel (not annotated in GENCODE, dark) or previously annotated (light). The number of events considered is shown above each bar.

**Extended Data Figure 6.**
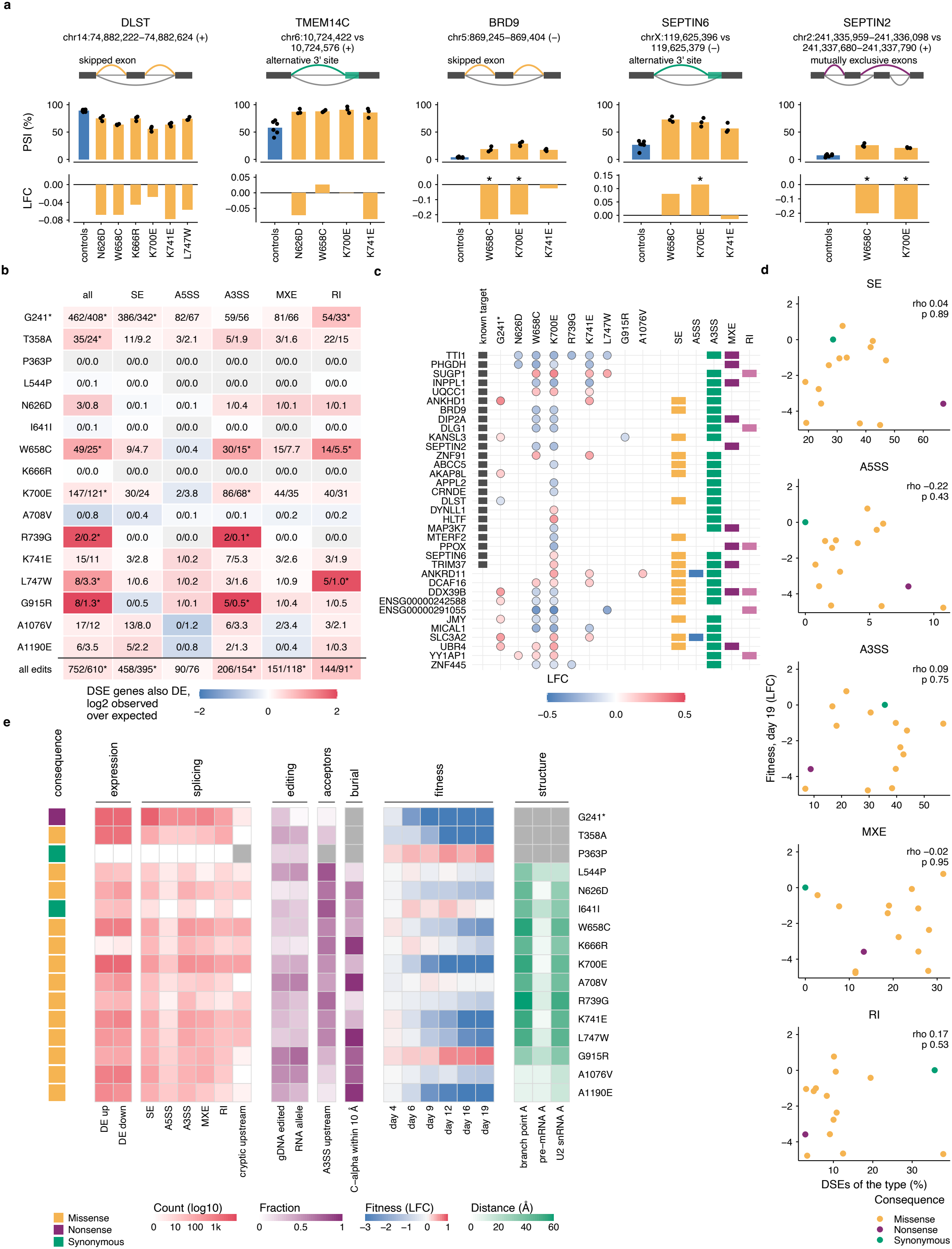
Missplicing, gene expression, structural, and other features of arrayed-tested *SF3B1* variants. **a.** Splicing and expression changes of a further five known *SF3B1* targets in addition to what is shown in Fig. 4c. Top: illustration of splicing event type; middle: PSI per variant for particular DSE; bottom: changes in expression of corresponding gene. Bars represent mean for missense variants (yellow) or intergenic control (blue), asterisks indicate FDR < 0.05 (edgeR). Genomic coordinates (GRCh38) indicate location of alternative sites (A3SS) or segments (SE, MXE). **b.** Genes with a DSE that are also differentially expressed (DE), shown by variant and splicing event type. Numbers in the cells indicate the number of observed versus expected DE genes, with column totals at the bottom. Color represents the log2 ratio (gray if no DE genes were detected). Asterisks indicate FDR < 0.05 (Mantel-Haenszel test). **c.** Genes with a DSE and differentially expressed in the same variant. Dot colour indicates expression change (LFC). Splicing event types in the corresponding gene are annotated to the right. Previous knowledge of the target is indicated in the “known target” column. Additional genes (no ‘known target’ mark) which were found in at least three *SF3B1* variants in our study are shown. **d.** Lack of association between relative frequencies of DSE types and fitness (day 19 LFC from bulk fitness screen). rho is the Spearman correlation, p-value is from label permutation over 10,000 draws. **e.** Features of each variant (columns), ordered along the protein (rows, top to bottom): variant type (consequence: missense, nonsense, synonymous), number of DEGs (expression), number of DSEs per splicing event type (splicing), editing fraction on the genomic DNA (gDNA)- vs RNA-level (editing), upstream A3SS fraction (acceptors), burial of the residue within the protein as measured by C–alpha within 10 angstrom (burial), and screen fitness LFC per day (fitness), as well as distances from the respective residue to the branch point adenosine, pre-mRNA, and U2 snRNA (PDB 9K1R) (structure). Gray boxes indicate values that could not be determined, either due to the variant being synonymous or nonsense, or the lack of structural resolution.

## Supplementary Tables

Supplementary Table 1. Design of pegRNA library.

Supplementary Table 2. Summary of fitness and scPE-seq screen results.

Supplementary Table 3. cNMF gene spectra scores.

Supplementary Table 4. GSEA annotations of cNMF programs.

Supplementary Table 5. Changes in cNMF program usage per variant per day.

Supplementary Table 6. DSEs and differential expression in known *SF3B1* targets.

Supplementary Table 7. Custom pegRNA hybridization probes.

Supplementary Table 8. PCR primers for next-generation sequencing.

## Notes

### Competing Interest Statement

The authors have declared no competing interest.

### Summary of Updates

Fixed issues with rendering of Figure 2, Extended Data Figures 3 and 4

